# A simple set of behavioral rules can recapitulate Hymenoptera social diversity

**DOI:** 10.64898/2026.12.14.774041

**Authors:** Daniel Jorge, Sarah D. Kocher, Corina E. Tarnita

**Affiliations:** Department of Ecology and Evolutionary Biology, Princeton University, Princeton, NJ 08544, USA; Department of Integrative Biology, University of California, Berkeley, Berkeley, CA 94720 USA; Howard Hughes Medical Institute, Chevy Chase, MD, USA

## Abstract

The organization of social groups can vary dramatically, even among closely related species^1,2^. Hymenoptera offer a particularly striking example^3–5^. Though famous for their emblematic eusocial colonies, Hymenoptera inhabit a vast lifestyle space: solitary nesters, casteless societies, colonies marked by reproductive skew, and many intermediate forms. Despite longstanding interest, how this diversity arises and how best to organize it remain open questions. This gap has exacerbated an already disproportionate interest in eusociality at the expense of broader social diversity and impeded efforts to resolve long-standing questions on the evolution of sociality^6–8^. Here, we construct a mathematical model in which social organization emerges bottom-up, from an ancestral behavioral toolkit spanning two axes: the well-studied reproductive inhibition and the largely overlooked dispersal propensity. The exploration of this behavioral space is sufficient for our model to reproduce the gamut of naturally occurring variation in social organization observed across Hymenoptera. And by treating social organization itself as an outcome to be explained, our approach organizes this emerging social diversity by the mechanisms that produce it, without imposing an intrinsic hierarchy among social forms. In the process, our model also uncovers the mechanistic basis of evolutionarily relevant phenomena, such as cheating, parent-offspring conflict, and temporary co-nesting^3,5,9^. Owing to the model’s anchoring in an ancestral ground plan, altogether our results provide the substrate for elucidating the evolutionary origins of sociality in Hymenoptera.

## Main

Efforts to chart the vast social diversity of Hymenoptera have been largely shaped by a fascination with eusocial taxa^7^. As a result, a wide range of social forms have often been forced into a categorical classification system that takes as a starting point the defining traits of the most complex eusocial societies—overlapping generations, reproductive division of labor, alloparental care, or morphological castes—and classifies other types of social groups based only on the subset of complex eusocial traits they possess^3,7,8^. Such a classification system can encourage ladder-like thinking about social evolution, create constraints on the study of evolutionary transitions, and present challenges for comparative work by forcing the bundling of traits that could vary independently^10,11^. Furthermore, competing classifications often disagree over which traits define advanced eusocial societies^7^, and the growing discovery of unexpected life histories has continually outpaced existing terms^8,12^. Despite repeated attempts at revision^6,8,11,13^, the state of the art is a fragmented landscape that has made it difficult to study social diversity comparatively. In response, many have called for viewing sociality as a continuum rather than as discrete categories^14–16^, but a clear and broadly applicable framework for organizing this continuum has yet to emerge.

Beyond the challenge of organizing social diversity lies a more fundamental gap: we still know remarkably little about how it arises. Theoretical studies have overwhelmingly focused on the ultimate question of *why* particular social types evolve^17–21^—especially on the selective pressures that favor eusociality over solitary life. The proximate question of *how* these social types emerge from individual behavior, however, has received far less theoretical attention, with the notable exception of emergence of dominance hierarchies^22–24^.

Here, we build social organization from the ground up, by simulating a colony’s development as an emergent outcome of its members’ behaviors. We focus on behaviors that could have already been present in a solitary ancestor and subsequently co-opted for social living (i.e., a ground plan^25,26^). In our model, females repeatedly face two fundamental decisions: whether to stay at the nest or disperse, and whether to reproduce or not (Fig. 1a). With simple regulation rules underlying these behaviors (Fig. 1b,c), the model simulates colony development, i.e., colony growth and the emergence (or lack thereof) of reproductive differentiation. Despite starting with a simple, ancestral ground plan, we are able to recapitulate the wide range of known social organizations (Figs. 2, 3), uncover the principles to organize this diversity, as well as inform investigations into evolutionary origins of social living (Fig. 4).

**Figure 1:**
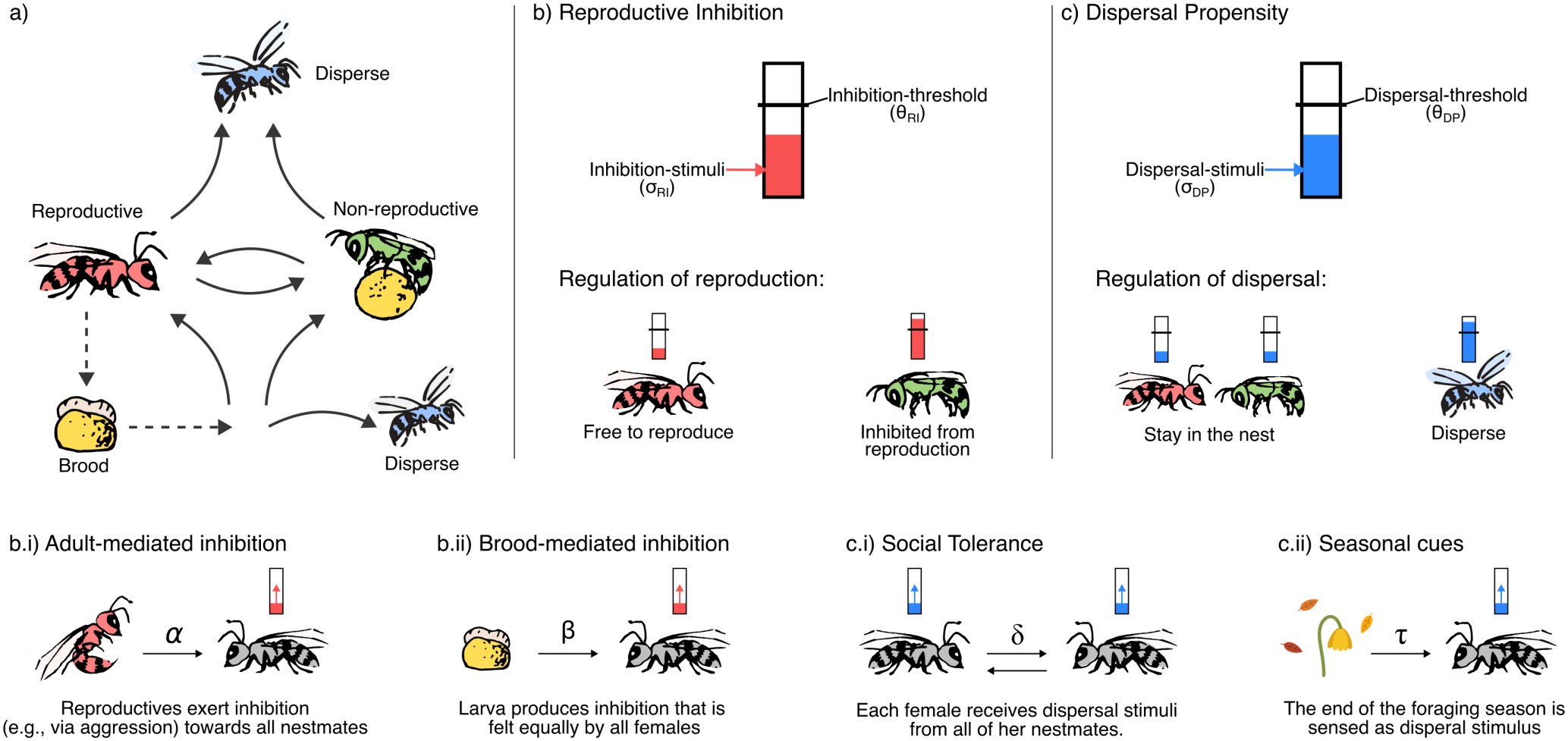
Model schematic. We model the development of a colony that begins with a single female and may grow through reproduction. (**a**) Females can switch between reproductive (red) and non-reproductive (green) states or disperse (blue). Reproductives lay eggs, which develop into newly emerged females who either join the nest in one of the two behavioral states or disperse. Dashed arrows indicate reproduction and development; solid arrows indicate behavioral transitions. (**b**) Reproductive state depends on the inhibition stimulus (*σ*_*RI*_) relative to the inhibition threshold (*θ*_*RI*_): low inhibition stimulus permits reproduction, whereas high inhibition stimulus suppresses it. Bars show stimulus levels (red fill) relative to thresholds (black lines). (**b.i**) Adult-mediated inhibition (e.g., via aggression) increases reproductive inhibition stimuli in recipients. Only reproductive females exert inhibition, distributing its strength (*α*) equally among their nestmates. (**b.ii**) Brood-mediated inhibition (*β*) increases the reproductive inhibition stimulus equally for all adult females. (**c**) Nest residence depends on the dispersal stimulus (*σ*_*DP*_) relative to the dispersal threshold (*θ*_*DP*_): females remain when the stimulus is low and disperse when it is high. Bars show stimulus levels (blue fill) relative to thresholds (black lines). (**c.i**) To stay in the nest, a female must tolerate her nestmates, each of whom contributes *δ* to her dispersal stimulus. (**c.ii**) Seasonal cues associated with the end of the foraging season can also contribute to this stimulus, with *τ* representing a female’s sensitivity to such cues. See Methods for the stimulus and response functions and Table 1 for the parameters. Bee illustrations by Wenfei Tong.

**Figure 2:**
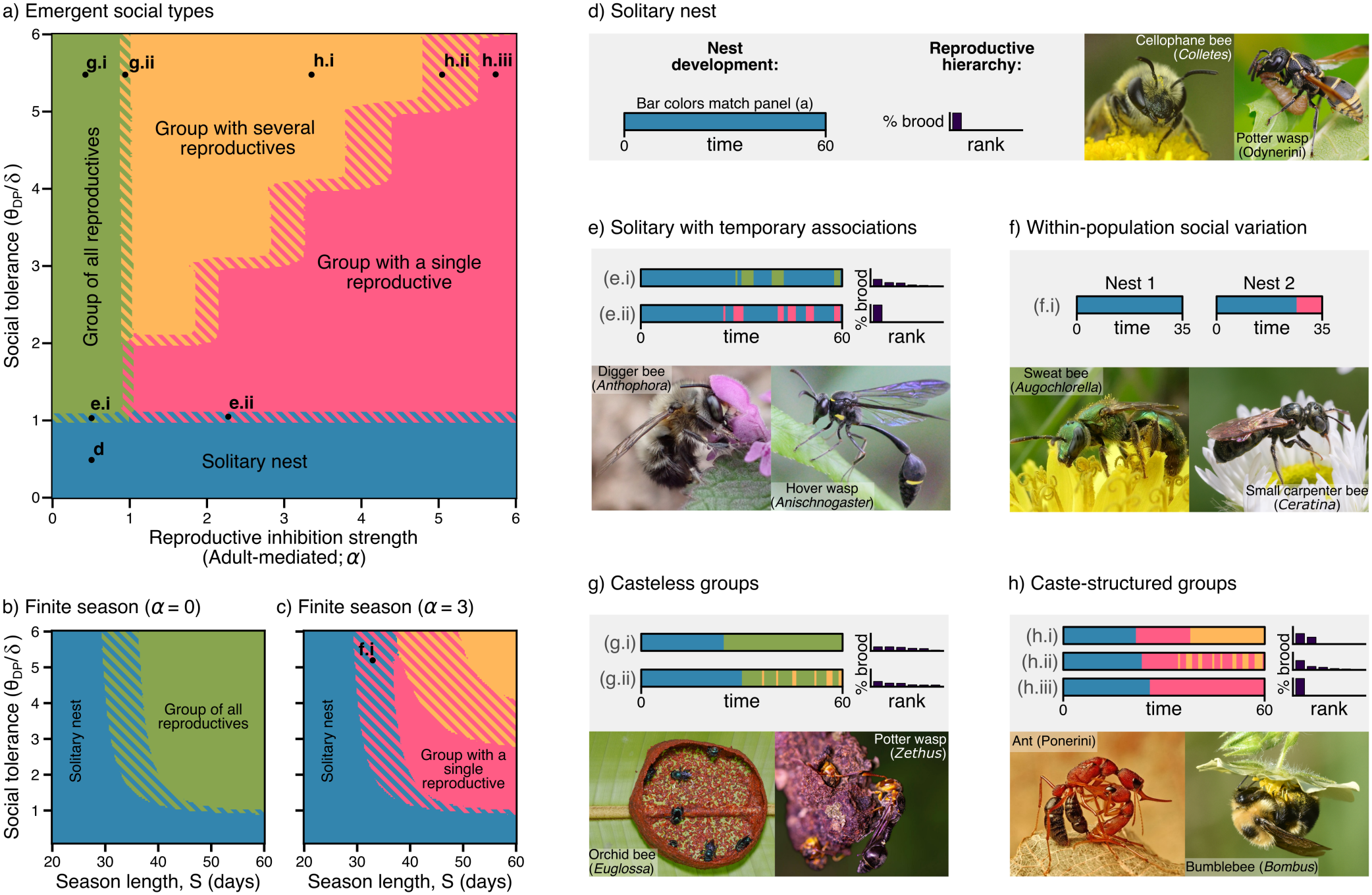
Hymenopteran social diversity can be recapitulated by varying the dispersal propensity and adult-mediated inhibition strength. Starting from a single founding reproductive female, colony development depends on social tolerance (*θ*_*DP*_*/δ*) and on adult-mediated inhibition strength (*α*), whose interplay determines the (**a**) emergent social type, evaluated at the stationary state for each parameter combination. Social types are classified as solitary nesting (blue), groups composed entirely of reproductives (green), groups with several reproductives and non-reproductive individuals (yellow), or groups with a single reproductive female and non-reproductive individuals (pink). Hatched regions in panel **a** indicate combinations of outcomes (see panels **e.i, e.ii, g.ii**, and **h.ii**, and Methods). (**b, c**) Emergent social types when seasonal cues also contribute to the dispersal stimuli (season length denoted by *S*; see Methods), shown for *α* = 0 (**b**) and *α* = 3 (**c**). Example simulations (**d**–**h**) of nest development. We show the social type over time (colored as in **a**), along with the reproductive hierarchy: the cumulative proportion of brood contributed by each individual throughout the simulation, ordered from highest to lowest. (**d**) In most bees and wasps (e.g., cellophane bees and potter wasps), a female remains solitary, and her offspring disperse upon eclosion. (**e**) Some solitary species exhibit temporary co-nesting of two reproductives (**e.i**; e.g., *Anthophora plumipes* digger bee^59^) or of a reproductive and a non-reproductive (**e.ii**; e.g., *Anischnogaster* sp. hover wasp^9^). (**f**) With a finite season, some nests with identical parameters (**f.i** in panel **c**) can become social while others remain solitary, similar to patterns in sweat bees (e.g., *Augochlorella*^60^) and small carpenter bees (e.g., *Ceratina*^61^). (**g**) Casteless societies entirely composed of reproductive females (**g.i**) are common in bees (e.g., orchid bees^62^; *E. cybelia* photograph by Thomas Eltz). In some groups, temporary castes emerge before reverting to an all-reproductive casteless state (**g.ii**; e.g., *Zethus miniatus*^63^; photograph by Jéferson Pedrosa). (**h**) Caste-structured societies can have several reproductives (**h.i**), one single reproductive (**h.iii**), or alternate between the two types (**h.ii**), as seen in poneroid ants^5^, sweat bees^3^, paper wasps^64^, and bumblebees^3^; examples shown are *Harpegnathos saltator* and *Bombus terrestris*. Simulation details and outcome definitions are provided in Methods.

**Figure 3:**
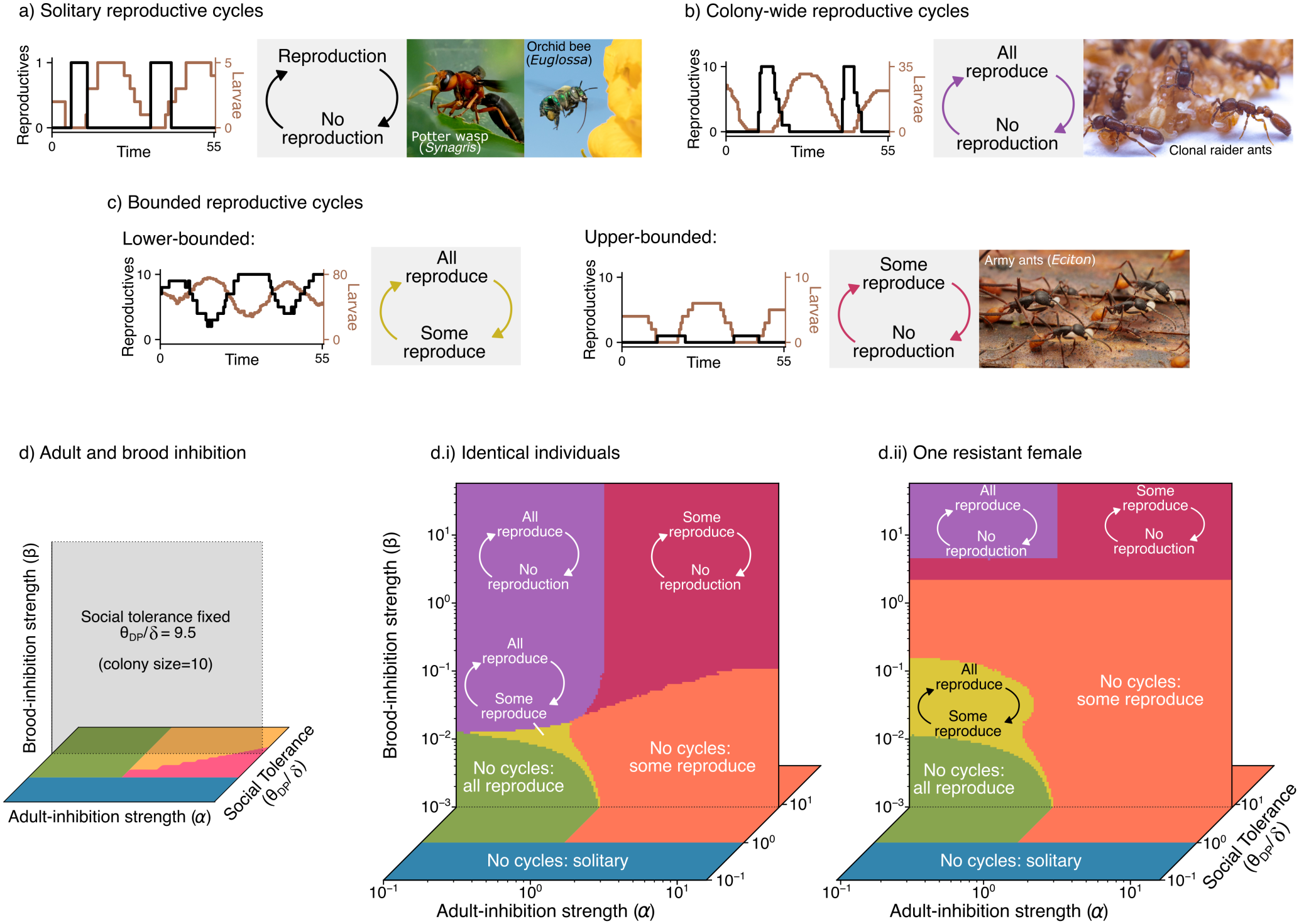
Brood inhibition generates reproductive cycles; adult inhibition or inhibition-threshold heterogeneity can introduce caste structure. (**a,b,c**) Example trajectories (black, reproducing adults; brown, larvae) and diagrams showing changes in reproductive activity. (**a**) A solitary female alternates between reproducing and pausing reproduction as her brood accumulate and mature, as in subsocial wasps (*Synagris*^82^) or as in orchid bees (*E. dilemma*; photograph by Thomas Eltz). (**b**) Adults alternate synchronously between reproductive and non-reproductive phases, generating colony-wide cycles, as in clonal raider ants (photograph by Daniel Kronauer). (**c**) Bounded cycles alternate between all and some adults reproducing (lower-bounded cycles), or between some and no adults reproducing (upper-bounded cycles, as in some army ants). (**d**) Brood inhibition adds another dimension to the behavioral space shown in Fig. 2a (color scheme is retained on the base plane). We fix social tolerance *θ*_*DP*_*/δ* = 9.5 (corresponding to a colony size of *N* = 10), assume no seasonal effect on dispersal, and map the most common outcome across independent simulations for each combination of brood inhibition strength (*β*) and adult inhibition strength (*α*), with (**d.i**) identical females (*θ*_*RI*_ = 1) or (**d.ii**) one resistant female (Θ_*RI*_ = 20; all others have *θ*_*RI*_ = 1). Green = reproduction without cycles by all females; Orange = reproduction without cycles by only some females; Purple = colony-wide cycles; Yellow = lower-bounded cycles; Magenta = upper-bounded cycles. Simulation details and outcome definitions are provided in Methods.

**Figure 4:**
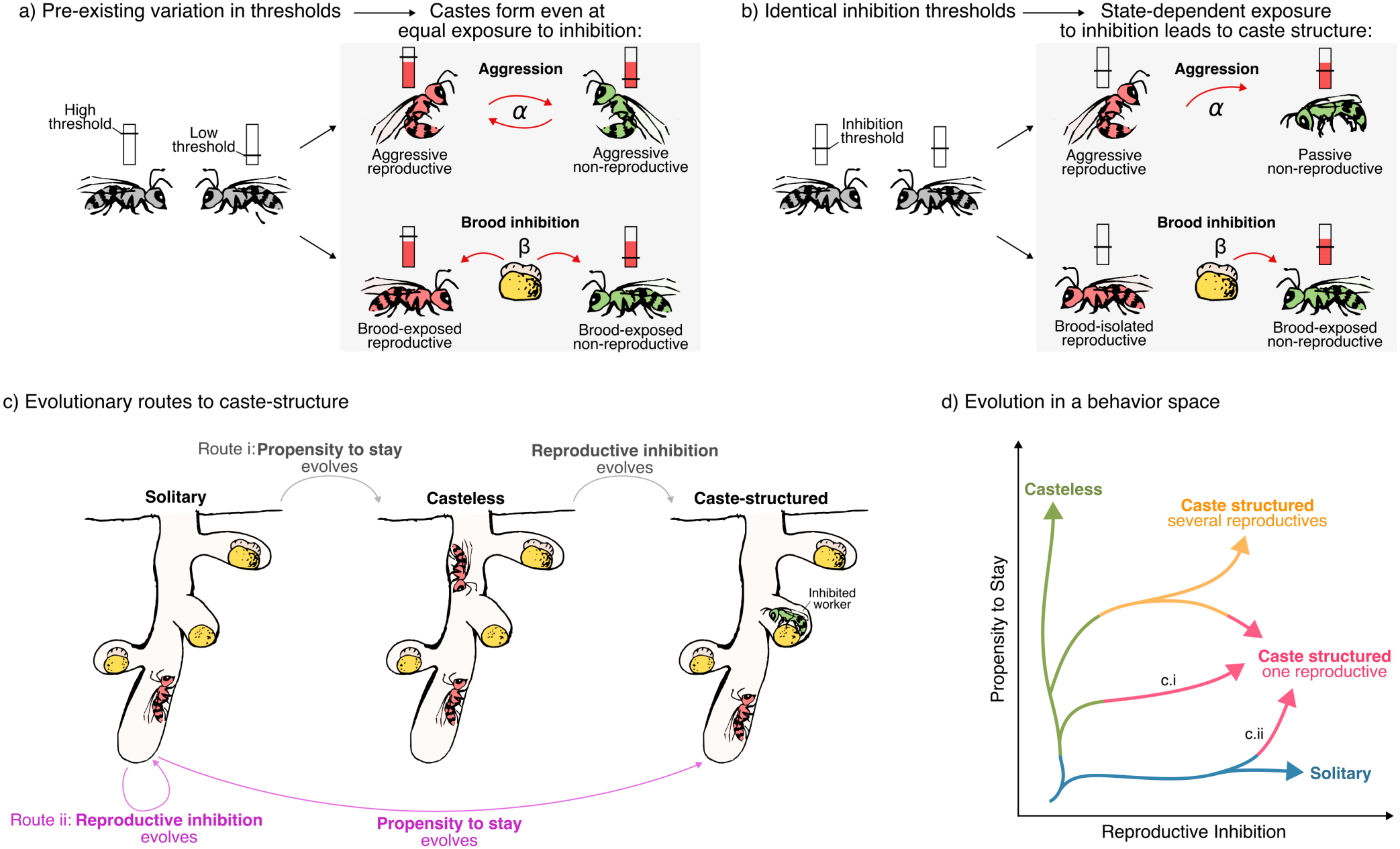
Mechanisms of caste formation and possible evolutionary routes. Red and green females are reproductive and non-reproductive, respectively. Red arrows indicate inhibition; bars show inhibition perceived (red fill) relative to individual thresholds (black lines). (**a**) Pre-existing variation allows females to respond differently to the same inhibition, illustrated here by differences in thresholds (gray individuals on the left). Castes can then arise even if females perceive the same inhibition. (**b**) State-dependent inhibition produces castes by allowing females in the reproductive state to be less exposed to inhibition, or to be more resistant to it. Castes can then arise from identical females (gray individuals on the left). (**c**) Two evolutionary trajectories starting from solitary and ending in caste-structured groups. Along route i (gray arrows; **c.i** in **d**), the propensity to stay evolves first, producing casteless groups in which inhibition later evolves and establishes castes. Along route ii (magenta arrows; **c.ii** in **d**), inhibitory mechanisms evolve first, but their capacity to generate caste structure remains cryptic in a solitary lineage. A subsequent increase in the propensity to stay then produces caste-structured groups directly, without a casteless intermediate. (**d**) Evolution can be represented as a trajectory in the behavioral space given by reproductive inhibition and propensity to stay. Here, we show some possible evolutionary trajectories. Bee illustrations by Wenfei Tong.

The regulation of reproduction has been extensively studied across the Hymenoptera. A rich body of empirical work has shown that whether an individual reproduces is largely regulated by a suite of inhibitory mechanisms, which we collectively term *reproductive inhibition* (Fig. 1b). Such inhibition stimuli typically arise either from reproductive individuals (Fig. 1b.i), in the form of aggression^27–30^, egg eating^31,32^, and/or queen pheromones^33–35^, or from brood^36–42^ (Fig. 1b.ii). Although these mechanisms have been primarily studied in social species, their origins could have preceded group living: for example, aggression could have been drawn from an existing solitary repertoire^25^ and brood inhibition from subsocial parental care^36^.

**Table 1:** Model parameters and values used. The total reproductive inhibition stimulus *σ*_RI_ depends on *α* and *β*, while the total dispersal stimulus *σ*_DP_ depends on *δ, τ, S*, and *w*. Stimulus strengths and thresholds are expressed in dimensionless model units. Higher thresholds indicate lower sensitivity to the corresponding stimulus. Time is measured in days. “Varies” denotes parameter values changed between analyses; specific values and response functions are given in the corresponding Methods sections.

| **Symbol** | **Description** | **Values used** |
|---|---|---|
| *δ* | Strength of the dispersal stimulus received from each adult nest-mate. | 1 (can vary) |
| *τ* | Conversion factor between seasonal cues and dispersal stimulus. Represents a female's sensitivity to the end of the foraging season. | 2 |
| *S*, *w* | Season length *S* is the time at which foraging availability *F*(*t*) drops to one half and *w* sets how gradual the decline is. | varies (*S*), and 5 (*w*) |
| *θ*<sub>DP</sub> | Response threshold for dispersal; represents an individual's will-ingness to disperse given social and seasonal cues. | varies |
| *α* | Strength of adult-mediated inhibition, produced via, e.g., aggres-sion, queen-pheromones, or egg eating. Only reproductive females produce inhibition. | varies |
| *β* | Strength of inhibition per larva, sensed equally by all adults. | varies |
| *θ*<sub>RI</sub> | Baseline response threshold for reproductive inhibition. | 1 |
| Θ<sub>RI</sub> | Elevated response threshold for inhibition in the resistant female. | varies |
| *b* | Egg-laying rate per reproductive female. | 0.5 day<sup>−1</sup> |
| *m* | Inverse mean brood-development time. | 1/30 day<sup>−1</sup> |
| *λ* | Maximum rate of behavioral switching and dispersal. | 1 day<sup>−1</sup> |
| *η* | Steepness of the response to either stimulus around its threshold. | 30; not used in Fig. 3 (see the corresponding Methods section) |

In the model, a female is either reproductive or not depending on the inhibition stimulus she perceives (*σ*_*RI*_) relative to her inhibition threshold (*θ*_*RI*_): low inhibition permits reproduction, whereas high inhibition suppresses it (Fig. 1b; see Methods for details). To systematically probe the different mechanisms underlying inhibition, we first examine adult-mediated inhibition (Fig. 2). We assume that each reproductive female in a nest exerts reproductive inhibition (e.g., via aggression) with strength *α* that is equally distributed among all her nestmates, while non-reproductives exert no inhibition (Fig. 1b.i; see Methods). We initially assume that all females are identical, sharing the same inhibition thresholds, which remain fixed throughout the dynamics. This provides a reasonable starting point because many Hymenoptera societies are composed of seemingly identical females, and even eusocial workers typically retain reproductive plasticity^3,5,43^. Subsequently, we probe the effects of individual variation in thresholds (Extended Data Fig. 3), as well as examine the role of brood inhibition (Fig. 3).

In contrast to the regulation of reproduction, the proximate mechanisms regulating whether a female disperses or stays in the nest remain poorly understood. While dispersal propensity is often considered as a regulator of social behavior in vertebrates and even some invertebrates^44,45^, it has been largely overlooked in social insects^46^. The handful of existing studies focus on social species and suggest that an individual’s *dispersal propensity* may depend on her social environment^47,48^, the presence of brood^49,50^, seasonal conditions^26,51,52^, age^53^, or developmental phenotype^26,48,54^. Evidence for how these factors regulate dispersal remains sparse, making it difficult to identify mechanisms that apply broadly across species. Moreover, when we think of the origin of group living, it is less clear which of these, and which other, mechanisms would have governed dispersal. However, it is reasonable to assume that sharing a nest would minimally have required that females tolerated their nestmates^55,56^. Consistent with this, in behavioral assays, solitary halictid bees show more avoidance of conspecifics than do social ones^57,58^ (although whether avoidance translates into nest dispersal remains unresolved). But the social environment is not the only relevant axis; environmental factors, such as season length, could have also influenced dispersal, as it likely regulated the timing of departure from the natal nest in solitary ancestors inhabiting strongly seasonal environments.

We therefore allow both social and environmental cues to contribute to a female’s dispersal stimulus (*σ*_*DP*_), which represents the pressure to leave the nest (Fig. 1c). A female is likely to disperse when this stimulus is high relative to her dispersal threshold (*θ*_*DP*_). We first focus on social tolerance as a regulator of dispersal (Fig. 1c.i; see Methods). We assume that the presence of each adult nestmate contributes *δ* to a female’s dispersal stimulus. Under this assumption, *θ*_*DP*_*/δ* represents her social tolerance: the number of nestmates required for her dispersal stimulus to surpass her dispersal threshold. Subsequently, we explore the interplay between social tolerance and season length in regulating dispersal (Fig. 1c.ii; see Methods).

With these rules, we simulate nest development starting from a single female. New females are introduced only via reproduction (Fig. 1a), but, unless otherwise stated, results are qualitatively the same if joiners were allowed, provided that there was no kin/nestmate discrimination. Moreover, we assume that once a female disperses from the nest, she can never return and is removed from the dynamics. See Methods for details on our simulations and Table 1 for the parameters. Throughout the text, we relate our theoretical findings to empirical examples across Hymenoptera. In Supplementary Information Section S4, we discuss these examples in greater detail alongside empirical evidence supporting the roles of the modeled mechanisms in shaping the emergent colony organizations.

### Dispersal propensity regulates group size

Assume, first, that social tolerance is the sole regulator of dispersal (Fig. 1c.i). At sufficiently low social tolerance (i.e., a low dispersal threshold relative to the dispersal stimulus from nestmates), females disperse upon eclosion, leading to solitary living (Fig. 2a,d). A slight increase in tolerance can allow females to co-nest, albeit only temporarily (Fig. 2a,e; hatched blue regions in panel a). Two kinds of temporary associations can emerge depending on the strength of the reproductive inhibition. At low inhibition, two reproductive females may temporarily co-nest (Fig. 2e.i), as observed in nest aggregations of solitary bees^59^ and wasps^65^. At high inhibition, a reproductive and an inhibited non-reproductive may temporarily co-nest, giving rise to a transient queen-worker association (Fig. 2e.ii), as documented in hover wasps^9^. Further increases in tolerance allow for the emergence of long-lasting groups that are increasingly large and with varied reproductive structures (Fig. 2a,g,h; Extended Data Fig. 1), determined by the strength of adult-mediated inhibition (see next section).

Alongside social tolerance, environmental conditions such as season length may influence whether groups can form. For example, when foraging opportunities for feeding and provisioning become scarce at the end of the season, females could be cued to disperse and overwinter (Fig 1c.ii; see Methods). Under these conditions, if nests are founded by a single female and no joiners are allowed, groups can only form if the season is sufficiently long for daughters to emerge and generations to overlap before dispersal is triggered. Even then, group living still requires mothers and daughters to sufficiently tolerate one another to stay in the nest together (as above, the inhibition strength regulates the emergent reproductive structure; compare Fig. 2b and Fig. 2c; see also Extended Data Fig. 2). Thus, given sufficient social tolerance, variation in season length alone could drive transitions between solitary and social nesting, consistent with patterns observed in sweat bees along latitudinal and elevational gradients^66,67^. Such social plasticity has been demonstrated in *Halictus rubicundus*, where foundresses transplanted from a solitary northern population to a southern site produced social colonies^68^. At intermediate season lengths, stochastic variation in the timing of egg laying and brood development can give rise to both solitary and social nests under identical environmental conditions (Fig. 2f; hatched blue regions in panels b and c), reminiscent of the within-population social polymorphisms observed in some bees^12,60,61^. Thus, solitary nesting may conceal a capacity for group living when social tolerance is sufficient but ecological opportunities are lacking.

### Adult-mediated reproductive inhibition regulates reproductive differentiation in groups

Henceforth we focus on what happens when social tolerance permits group formation and seasonality does not constraint grouping. When adult-mediated inhibition is minimal, the emerging groups are entirely composed of reproductive females, which we term casteless societies (Fig. 2a and g.i, green). Such societies are widespread in bees (see chapter 5 of Ref.^3^) and wasps^64^, and even occur among some ant foundresses prior to worker emergence^69^. Slightly increasing inhibition can lead to the temporary emergence of reproductive division of labor (Fig. 2a and g.ii, hatched green and yellow): a female may become transiently inhibited from reproduction and engage in worker-like behavior before reverting to the reproductive state, consistent with observations in potter wasps^63^. Further increases in inhibition stabilize this dynamic, giving rise to permanent caste-structured societies, where one or a few females are reproductive while all others are inhibited from reproduction (Fig. 2a and h.i-iii, yellow and pink). Among extant species, caste-structured societies can consist of females from a single generation or overlapping generations (corresponding to semisocial and eusocial classifications, respectively^3^). In our results, castes refer solely to reproductive roles without requiring morphological differentiation, as in several bees (see chapter 9 of Ref.^3^), wasps (see chapter 4 of Refs.^9,70^), and queenless ants^71^.

As in nature^3,5,64^, caste-structured groups in our model can vary widely in the number of reproductive females. We find that the number of reproductives depends on the balance between inhibition strength and group size (Fig. 2a): stronger inhibition decreases the number of reproductives, because fewer are needed to dominate the nest; increasing group size increases the number of reproductives, because each one’s inhibitory impact is diluted and, thus, more reproductives are required to dominate the nest. The latter is consistent with empirical evidence in *Bombus terrestris*, where experimentally increasing group size promotes worker reproduction^72–74^. The same dilution effect can also play out throughout colony development: a female that initially monopolizes reproduction may lose that monopoly as the group grows (Fig. 2h.i), a pattern documented in bumble bees^72,74^ and orchid bees^31^. Selection favoring reproductive monopoly could, therefore, constrain the evolution of larger colonies even when larger groups are ecologically advantageous. Increasing group size while maintaining monopoly would then require the evolution of stronger inhibitory signals (e.g., stronger aggression or more potent queen pheromones). This could help explain why, across eusocial Hymenoptera, species with large colonies tend to exhibit an enhanced inhibitory repertoire^75^.

Since all females are identical in our model, no individual has an inherent advantage in acquiring or retaining reproductive status. Consequently, the emergent reproductive roles in caste-structured societies are not necessarily fixed. If inhibition is not strong enough, reproductives are not always able to permanently inhibit all non-reproductives. This leads to repeated changes in the number of reproductive females as individuals gain and lose reproductive status (Fig. 2h.ii, and Extended Data Fig. 3a), which can be accompanied by changes in reproductives’ identities. Such turnover in reproductive dominance has been documented across Hymenoptera, including bees, wasps, and queenless ants^64,76–79^. When inhibition becomes sufficiently strong, turnovers cease and reproductive females are able to permanently inhibit non-reproductives (Extended Data Fig. 3a).

Many extant species, however, depart from our assumption of identical females. Most strikingly, in eusocial taxa, females can greatly differ in their sensitivity to reproductive inhibition as a result of differences in developmental nutrition: better-nourished females—typically queens—may be more resistant^36,39,80^. To explore this possibility in a minimal setting, we take inspiration from the classic case of single-queen eusocial colonies and assign one female a higher inhibition threshold, Θ_*RI*_ *> θ*_*RI*_. We then vary Θ_*RI*_ and, to ensure that colony composition remains constant throughout the analysis, fix colony size and assume that all newly eclosed females disperse. We find that, regardless of Θ_*RI*_, the number of reproductive individuals remains unchanged (Extended Data Fig. 3b), but when Θ_*RI*_ is sufficiently high, the resistant female is guaranteed to be one of the reproductives (Extended Data Fig. 3c; Supplementary Information Result S2.3). If inhibition is not sufficiently strong and the number of reproductives fluctuates, the resistant female retains her reproductive role while others can gain or lose reproductive status. This pattern is consistent with what has been labeled ‘worker cheating’ in eusocial taxa: the queen remains reproductive while workers lay eggs opportunistically. Such behavior is widespread^81^, and our model suggests that it can emerge from the same behavioral rules that generate the reproductive division of labor, without requiring a distinct ‘cheater’ genotype.

### Brood-mediated inhibition produces reproductive cycles and can aid caste formation

So far, we have shown that simple reproductive inhibition and dispersal propensity rules can produce a wide range of hymenopteran lifestyles—from solitary nesting through casteless groups to caste-structured colonies, the latter with or without stable hierarchies. But we have only explored how interactions among adults shape colony organization. In nature, brood also play an active role, in particular by inhibiting the reproduction of adults^36–40^. The best-understood examples are pheromones produced by larvae that divert adult females from reproduction toward provisioning^41,42^. Accordingly, we expand our model to include brood-mediated inhibition by allowing larvae to produce an inhibition stimulus of intensity *β* that is experienced by all adults in the colony (Fig. 1b.ii; see Methods), consistent with a volatile larval pheromone^41^.

Sufficiently strong brood inhibition (*β*) can generate reproductive cycles (Fig. 3a-c): abundant larvae inhibit egg laying; as larvae mature and their numbers decline, adults resume reproduction, producing a new cohort of larvae that re-establishes inhibition. When nests are solitary (e.g., due to low tolerance), a lone female alternates between reproduction and arrest (Fig. 3a), consistent with provisioning phases in subsocial wasps^82–84^ or guarding phases in solitary orchid bees^85^. Thus, brood inhibition provides a potential proximate explanation for reproductive cycles in solitary species (the basis of the ovarian ground plan hypothesis^25^). When groups form, different types of cycles are possible depending on the interaction between adult inhibition, brood inhibition, and inhibition threshold heterogeneity (Fig. 3d). We provide a detailed classification of these regimes in the Supplementary Information Section S3; here we focus on the main results.

When all females in a nest share the same inhibition threshold, brood inhibition alone cannot produce caste structure. Without adult inhibition, either all females in a nest reproduce, or they engage in a colony-wide cycle, alternating between reproduction and arrest (as in clonal raider ants^41^; Fig.3b). Introducing adult inhibition enables caste structure, in which only some females can reproduce, either persistently or cyclically (Fig. 3d.i). In the latter case, colonies alternate between states in which all or only some females reproduce (lower-bounded; Fig. 3c), or between states in which some or no females reproduce (upper-bounded, as in some army ants^86,87^; Fig. 3c). Although brood inhibition alone cannot lead to caste structure, it can facilitate its emergence where adult-mediated inhibition alone would be insufficient (see the orange, red, and magenta regions for *α <* 1 in Fig. 3d.i). This is consistent with experimental evidence that queens and brood jointly regulate worker reproduction in some eusocial species^39,40^.

When females differ in their inhibition thresholds, however, brood inhibition alone can lead to caste structure (see yellow, red, and magenta regions for minimal *α* in Fig. 3d.ii). In this case, persistent or cyclical castes arise when brood suppresses reproduction in females with low thresholds but not in resistant females with high thresholds.

### Two pathways towards caste formation

Our model uncovers two non-mutually exclusive pathways to achieve caste structure: via pre-existing individual variation in inhibition thresholds and/or via reproductive-state-dependent inhibition (Fig. 4a,b). These pathways have been discussed in the broad work on division of labor in social colonies^24,88^; here we provide the mechanistic requirements for each pathway in the context of reproductive division of labor.

Under pre-existing variation, females differ in their inhibition thresholds before reproductive roles are established. More resistant females can therefore reproduce at levels of inhibition that suppress their nestmates, allowing castes to form even when all females experience the same inhibition (Fig. 4a). These threshold differences can arise during development and predispose some females towards reproductive roles^36^. This pathway, thus, could apply to the many eusocial species where reproductive castes are developmentally differentiated, provided that development produces differences in thresholds between queens and workers.

Under state-dependence, being in the reproductive state reduces the chance a female becomes inhibited. For example, if reproductives are aggressive and non-reproductives are passive, reproductives receive less aggression and thus experience less inhibition than non-reproductives (Fig. 4b). Such associations between reproductive state and aggression (or the production of inhibitory pheromones) occur across Hymenoptera^30,73,89,90^. State-dependent inhibition also occurs if reproductive females experience less brood inhibition by having less contact with brood (Fig. 4b), or if entering the reproductive state raises a female’s inhibition threshold (consistent with evidence from honeybees^91^). State-dependence therefore gives reproductives an inhibitory advantage over non-reproductives, allowing castes to emerge even among initially identical females. This mechanism may therefore underlie caste structure both in species that show little evidence of developmental caste differentiation^3,9,70,71^ and in groups of seemingly identical workers following queen loss^73,89^.

### The origins and evolution of sociality: new avenues for empirical and theoretical work

We identify two distinct components of social variation whose evolutionary histories warrant separate investigation: group formation, regulated by dispersal propensity, and reproductive division of labor, regulated by reproductive inhibition. Although we focused here on social insects, these behavioral mechanisms can also regulate social organization in vertebrates^45^, which provides a future opportunity to generalize our framework and unify study across fields.

Decoupling group formation and reproductive division of labor is especially powerful when we think about the origins of sociality. If dispersal propensity can evolve independently of reproductive inhibition, then changes in dispersal alone can lead to gains or losses of group living. Yet, this has so far gone underappreciated. For instance, comparative studies probing the origin of eusociality often code casteless species as solitary or omit them altogether, thereby making any gains or losses of group living that come without reproductive division of labor go undetected^11^. This approach, therefore, obscures whether the traits underlying reproductive inhibition evolved before, alongside, or after the onset of group living (compare routes i and ii in Fig. 4c). It also makes it difficult to distinguish genes and traits associated with the origin of group living from those associated with reproductive division of labor.

Our framework can be used to revisit long-standing questions about the origins of sociality in Hymenoptera because it is grounded in behaviors that could have been present in solitary ancestors. For instance, mechanisms underlying the propensity to stay need not initially have evolved as an adaptation to group living. In several solitary species, conspecifics nest in close proximity; in others, offspring can temporarily overlap with their solitary mothers^3^. Both contexts require some degree of social tolerance. Given suitable environmental conditions (e.g., long seasons), selection could favor increased tolerance and facilitate the evolution of shared nesting. The relatedness of the resulting groups could then depend on the context in which tolerance evolved. Behavioral assays in solitary species on which cues promote dispersal could reveal which responses might have already been present in solitary ancestors. Similar assays in species exhibiting temporary or conditional cohabitation^12,68,90,92,93^ would then offer an opportunity to identify the conditions under which otherwise solitary females stay together. Uncovering the basis of dispersal propensity, and of social tolerance in particular, could thus open a promising, underexplored frontier for empirical and theoretical research.

The origins of mechanisms underlying reproductive inhibition could likewise precede group living^25,36^: aggression could be drawn from an existing solitary repertoire, brood inhibition from subsocial parental care, and differences in inhibitory sensitivity from developmental variation in nutrition. A solitary lineage possessing such inhibitory mechanisms could, therefore, develop reproductive division of labor immediately upon the evolution of group life (route ii in Fig. 4c)—a possibility that could be investigated with artificial-grouping experiments in extant solitary species. Such experiments already reveal the possibility of emergent division of labor, but most studies^94–96^ focus on task rather than reproductive division of labor (see Ceratina for a notable exception^97^), and the species studied likely represent reversals from social life, rather than the solitary outgroup. Another useful empirical direction would focus on the role of brood inhibition. Testing for brood inhibition in solitary species and in their social relatives could help assess whether it predates social living and may thus have aided the origins of reproductive division of labor. Solitary progressive provisioners are promising candidates for such studies because their prolonged contact with brood and their typical subsocial reproductive cycle suggest susceptibility to brood inhibition.

As social living evolves, the same mechanisms that organize a group also create the potential for conflict within it. For instance, conflict can arise as individuals leverage the inhibition and dispersal stimuli to influence the behavior of others: brood inhibition can prolong parental care (parent–offspring conflict^98^), adult inhibition can suppress other females’ reproduction (queen control^75,99^), and dispersal stimuli can pressure nestmates to leave (conflict over group membership^100^). A female’s own response thresholds, in turn, can allow her to resist such influence, enabling her to stay in the nest despite pressure to disperse and/or to reproduce despite inhibition (worker cheating^75^). Whether females become more effective at manipulating others or better able to resist manipulation may therefore depend on how stimulus strength and response thresholds evolve relative to one another. Understanding these dynamics requires measuring both stimulus strength and response thresholds across extant species and tracing their joint evolution, which could shed new light on the long-standing debate over whether manipulation or resistance has the evolutionary edge^75,101^.

Overall, the decoupling of group formation and reproductive division of labor unlocks a diversity of evolutionary trajectories (Fig. 4d). Thus, this framework provides all the ingredients so that, when placed into an encompassing ecological context and allowing the traits governing dispersal and inhibition to evolve, we can simultaneously ask: what is required to maintain the vast observed social diversity? are there ecologically favored trajectories towards or away from eusociality? and how do different life histories and emergent relatedness structures affect these trajectories?

## Extended data figures

**Extended Data Figure 1:**
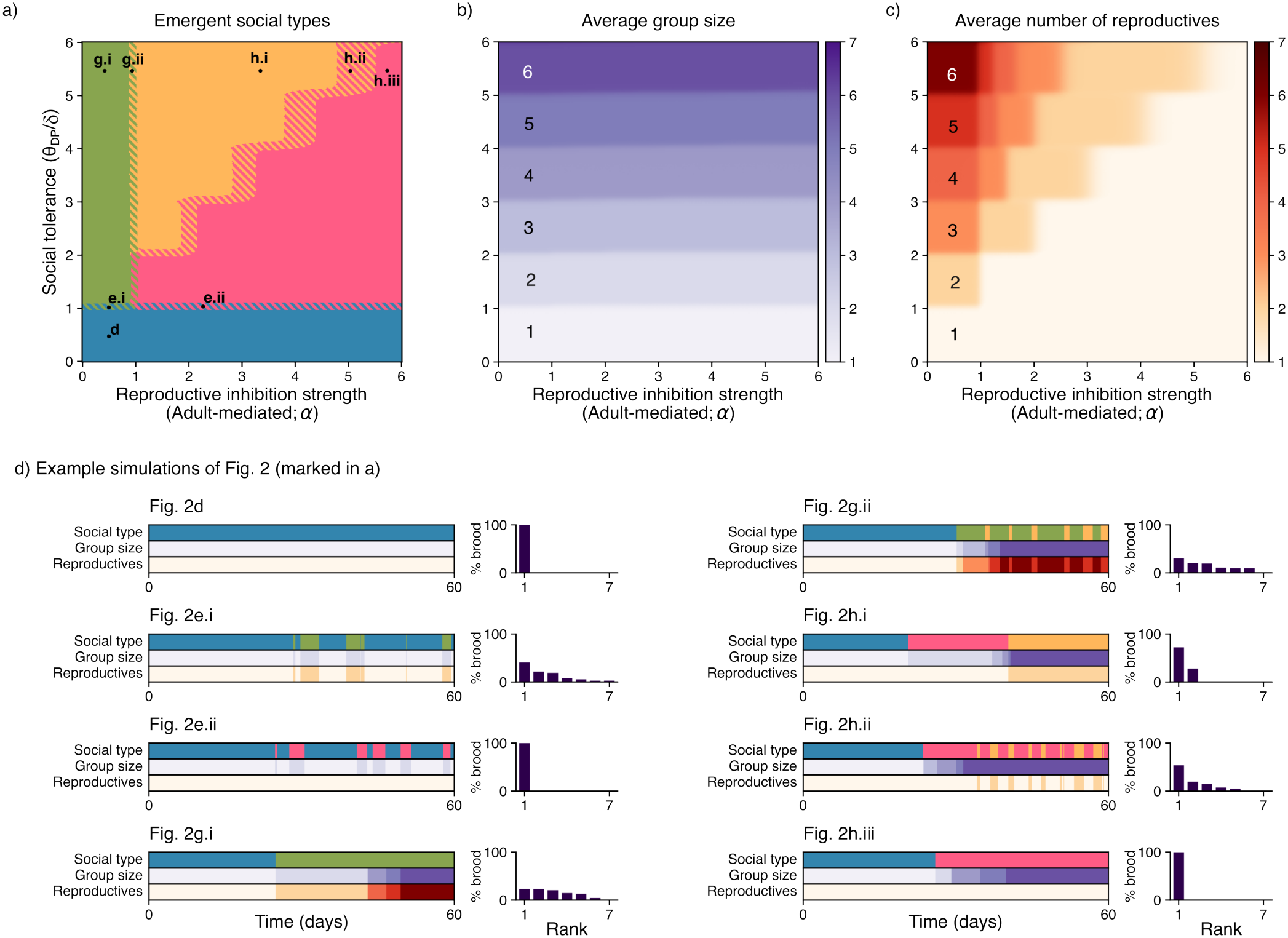
Emergent social types, group size, and number of reproductives. Starting from a single founding reproductive female, colony development depends on social tolerance (*θ*_DP_*/δ*) and on adult-mediated inhibition strength *α*, whose interplay determines the (**a**) emergent social type (same as Fig. 2a), (**b**) average group size, and (**c**) average number of reproductives. We evaluate these outcomes at the stationary state for each parameter combination. Social types are colored as in Fig. 2, and hatched regions in **a** indicate combinations of outcomes between which colonies alternate in the stationary state (see Methods). (**d**) Example simulations shown in Fig. 2d, e, g, and h, with their parameter combinations marked in **a**. For each simulation, we show the social type, group size, and number of reproductives over time (colored as in **a, b**, and **c**, respectively), along with the reproductive hierarchy: the proportion of brood contributed by each individual throughout the simulation, ordered from highest to lowest. Simulation details and outcome definitions are provided in Methods.

**Extended Data Figure 2:**
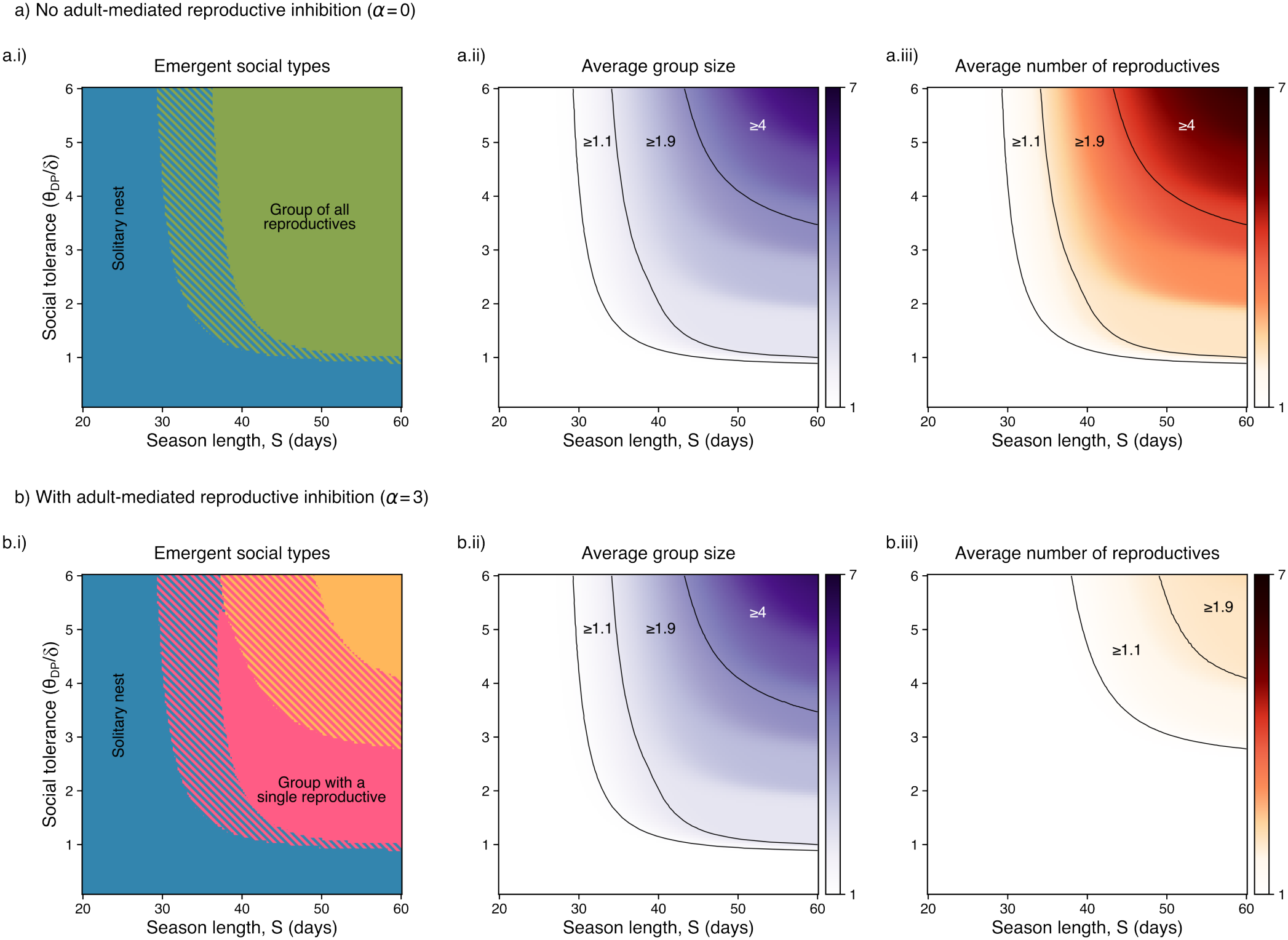
Emergent social types when both season length and social tolerance affect dispersal. Here, each female’s dispersal stimulus combines the seasonal cue with a contribution *δ* from each nestmate. Over a season, foraging availability falls, and its lack is sensed by females as a dispersal stimulus (see Methods). Season length (*S*) is the day on which availability drops to half; at that point the seasonal stimulus alone reaches the dispersal threshold *θ*_DP_ = 1. Time is counted from when the foundress starts laying eggs; as she must first emerge and build a nest, *S* is shorter than the full season length experienced in nature. For the social tolerance axis, we varied *δ* and plotted the results as a function of social tolerance *θ*_DP_*/δ* (we did not vary *θ*_DP_ itself because the same threshold governs the response to both social and seasonal cues). (**a**) Without adult-mediated reproductive inhibition (*α* = 0) and (**b**) with it (*α* = 3): (**i**) social organization of the nest just before the first female disperses (same as Fig. 2b, c); (**ii**) average group size and (**iii**) average number of reproductives at the same moment, with lines marking where the averages reach the values indicated. Simulation details are provided in Methods.

**Extended Data Figure 3:**
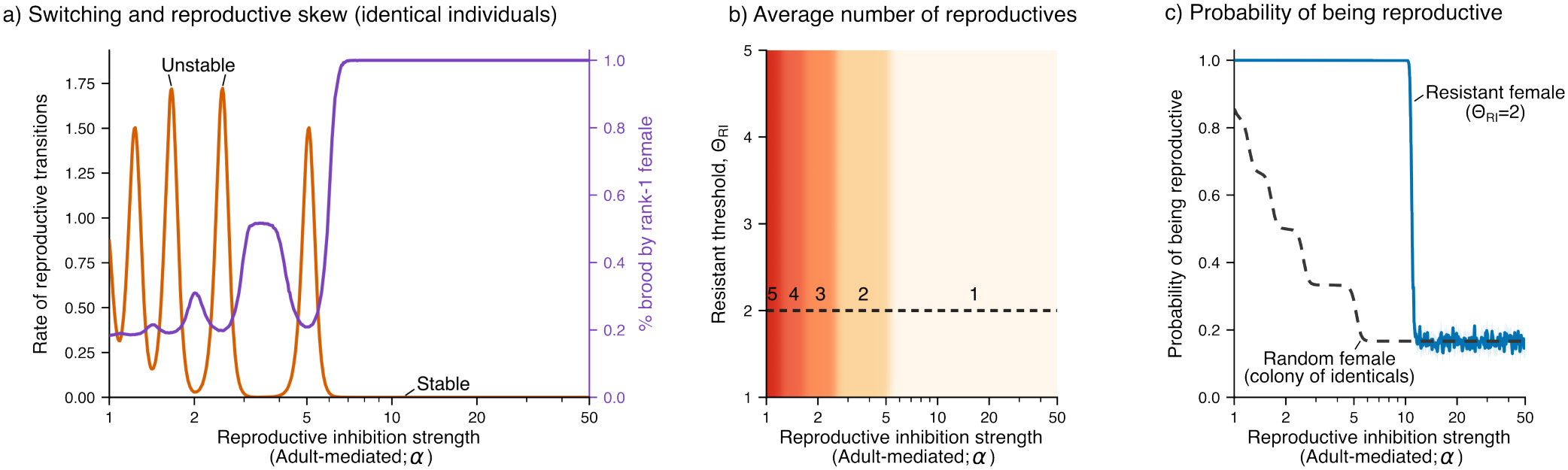
Reproductive turnover and individual heterogeneity in closed colonies. (**a**) Reproductive dynamics in colonies of six identical females; group size is fixed, and all newly emerged females are assumed to disperse immediately. Orange shows the average rate of transitions into and out of reproduction; purple shows the average fraction of brood produced by the highest-ranking female throughout one replicate simulation (right axis). Peaks in the rate of reproductive transitions identify unstable reproductive hierarchies, whereas rates approaching zero indicate stability. (**b**) Mean number of simultaneously reproductive females as a function of adult inhibition strength (*α*) and the inhibition threshold of a single resistant female (Θ_RI_); the remaining five females have thresholds *θ*_RI_ = 1. Darker shading indicates more reproductives. Numbers mark the average number of reproductives, and the dashed line identifies Θ_RI_ = 2, used in panel **c**. (**c**) Probability that the resistant female is reproductive (blue), compared with a randomly selected female in a colony of identical individuals (grey dashed). Resistance biases reproductive identity over a range of inhibition strengths, while having little effect on the number of reproductives (see Supplementary Information Results S2.2 and S2.3). Simulation details and outcome definitions are provided in Methods.

## Methods

### Model description

We model the dynamics of a single nest containing adult females and developing brood as a continuous-time stochastic process. Adult females occupy two reversible behavioral states: reproductive, in which they lay eggs, and non-reproductive, corresponding to activities such as provisioning and foraging. We denote their numbers by *R* and *P*, respectively, with total adult group size *N* = *R* + *P*. Each female has a fixed reproductive-inhibition threshold, *θ*_RI,*i*_, and dispersal threshold, *θ*_DP,*i*_. Females otherwise share the same behavioral and demographic parameters. We consider only females, and exclude adult and brood mortality.

#### Egg laying and brood development

Each reproductive female lays eggs at a constant rate *b*. Brood develop through egg, larval, and pupal phases, with a mean total development time of 30 days and a standard deviation of approximately 2.45 days. Only larvae produce brood inhibition (see Supplementary Information, Section S1.1). New adults arise through brood development, and females that disperse leave the focal nest permanently.

#### Reproductive Inhibition stimulus (*σ*_*RI*_)

Reproduction depends on the inhibition stimuli perceived. Such stimuli can arise from adults (e.g., via aggression or pheromones) and from larvae. Adult-mediated inhibition is expressed by reproductive females with strength *α* and distributed equally among her *N* − 1 nestmates. Non-reproductive females exert no inhibition. Brood-mediated inhibition is expressed by each larva with strength *β*, experienced equally by all adults. For *N >* 1, the reproductive-inhibition stimuli are therefore

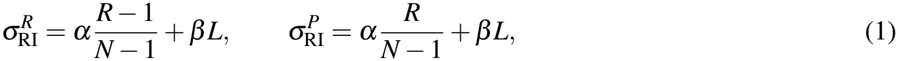

where *L* is the number of larvae. Adult inhibition is zero for solitary females.

#### Dispersal stimulus (*σ*_*DP*_)

Dispersal depends on the dispersal stimulus perceived. Such stimuli can arise from social cues. For instance, when social tolerance is considered, each nestmate contributes *δ* to her nestmate’s dispersal stimulus, and the perceived stimulus by a focal female is

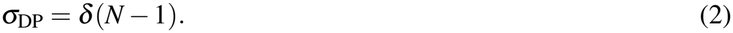

Dispersal could also be triggered by the external environment, in addition to social tolerance. For instance, seasonal cues could also contribute to the dispersal stimulus. We thus assume that dispersal is triggered by the end of the active season: the lack of foraging opportunities is perceived as a dispersal stimulus, yielding

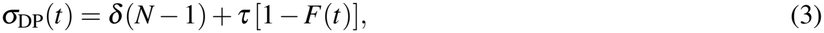

where *F*(*t*) = 1*/*{1 + exp[(*t* − *S*)*/w*]} is the foraging availability, which declines as the season ends, and *τ* is the sensitivity to its decline.

#### Threshold responses and behavioral transitions

Females respond to each stimulus according to its magnitude *σ* relative to their threshold *θ*, using the sigmoid response

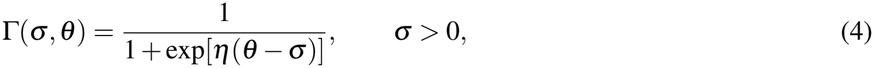

with steepness *η* = 30. We set Γ(0, *θ*) = 0 to prevent inhibition or dispersal in the absence of the corresponding cue. Reproductive females become non-reproductive at rate 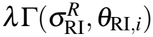, whereas non-reproductive females become reproductive at rate 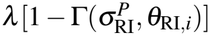. Residents disperse at rate *λ* Γ(*σ*_DP_, *θ*_DP,*i*_). Stimuli therefore affect switching rates rather than determining behavioral states instantaneously. Newly emerging females assess the nest as if they were already present. The same response function determines whether they disperse immediately or join as reproductive or non-reproductive residents. See Supplementary Information Section S1.4 and S1.5, for more details.

#### Inhibition threshold heterogeneity

In homogeneous colonies, all females share the same inhibition thresholds, with *θ*_RI_ = 1. To introduce heterogeneity, we assign one resistant female a higher inhibition threshold, Θ_RI_ ≥ *θ*_RI_, without changing her egg-laying rate or inhibition strength. To study reproductive organization at a fixed adult group size, we also simulate closed colonies in which residents never disperse and newly emerged females leave immediately.

The full model specification is provided in the Supplementary Information Section S1. Parameter values are shown in Table 1.

### Colony growth and social organization; Fig. 2a,d,e,g and h

To examine the emergence of social organization (Fig. 2), we simulated colony growth from a single reproductive founder, using identical females with *θ*_*RI*_ = 1. We assume dispersal mediated solely by social tolerance, no brood inhibition (*β* = 0), and set *b* = 0.5 day^−1^, and *λ* = 1 day^−1^. We varied Adult-mediated inhibition strength *α* and social tolerance *θ*_DP_*/δ* (*δ* = 1 and *θ*_*DP*_ varies) independently from 0 to 6. Simulations used the Gillespie algorithm. For each parameter combination, we analyzed the stationary state. Although this state is reached before 60 days of a simulation, we discarded the first 500 days and recorded colony composition daily over the following 50,000 days. We distinguished four social types: solitary females (*R* = 1, *P* = 0), groups consisting entirely of reproductives (*R >* 1, *P* = 0), and groups containing non-reproductives with either one (*R* = 1, *P >* 0) or several reproductives (*R >* 1, *P >* 0). Parameter combinations were assigned a single color when one type accounted for at least 90% of these observations; otherwise, hatching indicates the two most frequent types. The example simulations in Fig. 2d,e,g and h show the first 60 days; all simulations reach the stationary state within this time window. Reproductive hierarchies show each female’s cumulative share of eggs laid throughout the example simulation, ranked from highest to lowest.

### Season length as a dispersal cue; Fig. 2b, c, f

To examine how the end of the season interacts with social tolerance (Fig. 2b, c), we simulated colony growth in which both nestmates and the decline of foraging opportunities contribute to the dispersal stimulus, *σ*_DP_(*t*) = *δ* (*N* − 1) + *τ* [1 − *F*(*t*)]. Nests were founded by a single reproductive female without brood, and time was counted from the onset of egg laying (*t* = 0); the foundress’s emergence and nest construction were not modeled. During the season, foraging availability fell as *F*(*t*) = 1*/{*1 + exp[(*t* − *S*)*/w*]*}*, where the season length *S* is the time at which availability drops to one half and *w* = 5 days sets how gradual the decline is. Colonies were followed until *t*_end_ = *S* + 10*w*, when availability is effectively zero. All females, including the foundress, shared the dispersal threshold *θ*_DP_ = 1, and we set *τ* = 2, so that the seasonal cue alone reaches the threshold at *t* = *S*. Because *θ*_DP_ sets the response to both cues, we kept it fixed and varied only *δ*, reporting results against the social tolerance *θ*_DP_*/δ*, the number of nestmates at which the social stimulus alone reaches the threshold. Because the dispersal rate changes with time, we sampled resident dispersal exactly by thinning, proposing events at rate *λ N* and accepting each with probability Γ(*σ*_DP_(*t*), *θ*_DP_). We simulated 50,000 colonies per combination of *θ*_DP_*/δ* and *S*, without (*α* = 0; Fig. 2b) and with (*α* = 3; Fig. 2c) reproductive inhibition. Each colony was recorded just before its first resident dispersed, or at *t*_end_ if none did, and assigned to the social types of Fig. 2a. Each combination was colored by applying the 90% criterion of Fig. 2a to the fraction of colonies of each type; mean group size and mean number of reproductives were averaged over colonies at the same time point (Extended Data Fig. 2).

Because each colony contributes a single observation, hatching here combines two sources of variation that cannot be separated: differences among colonies and fluctuations within colonies captured at different moments. Where solitary nests mix with groups, the outcome is set by a race between brood development and the end of the season: a group forms only if a daughter emerges before the dispersal threshold is reached, which depends on stochastic egg-laying and development times. Where groups with one and several reproductives mix, colonies differ in group size when sampled, and larger groups dilute each reproductive’s inhibition, potentially leading to different classifications (pink to yellow in Fig.2a); in addition, the number of reproductives can fluctuate within a colony, as in Fig. 2h.ii and Extended Data Fig. 3. The other parameters not mentioned here remain fixed and are the same as in Fig. 2a.

### Reproductive switching, skew, and identity; Extended Data Figure 3

To quantify reproductive switching and individual contributions to reproduction (Extended Data Fig. 3), we simulated closed colonies of six females (Supplementary Information Section S1.6). All females were initially non-reproductive, residents never dispersed, and newly emerging adults left immediately. We compared colonies of identical females with *θ*_RI_ = 1 against colonies containing one resistant female with Θ_RI_ *>* 1. After excluding the first 50 days, we measured reproductive dynamics over the following 500 days. Switching was quantified as the total number of transitions into and out of reproduction per colony per day. Mean number of reproductives and individual reproductive occupancy were calculated by weighting each state by its duration. Because brood did not affect adult behavior, we simulated adult switching directly and sampled each female’s egg count from a Poisson distribution with mean equal to *b* times her total time spent reproductive during the observation window. Reproductive skew was measured as the largest individual share of eggs laid within each colony. The resistant female’s reproductive probability was the fraction of time she spent reproductive, averaged across colonies; the corresponding probability for a randomly selected female in identical colonies was calculated as the mean reproductive number divided by group size. Line panels used Θ_RI_ = 2 for the resistant female treatment. The other parameters not mentioned here remain fixed and are the same as in Fig. 2.

### Brood inhibition and reproductive cycles; Fig. 3

To examine brood-mediated dynamics (Fig. 3), we simulated closed colonies (Supplementary Information Section S1.6) containing one adult female for the solitary example and ten for social examples (the latter is consistent with a dispersal threshold *θ*_*DP*_ = 9.5 and *δ* = 1). All females were initially reproductive, with no brood; residents never dispersed, and newly emerging adults left immediately. We varied brood-inhibition strength *β*, adult-inhibition strength *α*, and the inhibition threshold of one resistant female, while the remaining females retained *θ*_RI_ = 1. Simulations ran for 1,500 days; the displayed examples show 55-day windows.

To simplify classification, we simulate the model using a sharp threshold response, equal to zero below the threshold and one at or above it (Supplementary Information, Section S2, equation S8). At each observation, we distinguished three colony-level states: none, some, or all females were free to reproduce. These correspond to all, some, or no females experiencing inhibition at or above their thresholds, respectively. Classifying inhibition rather than current reproductive status avoids interpreting temporary differences caused by asynchronous switching as a caste-structured phase. For example, in colony-wide cycles, all females may be released from inhibition simultaneously but become reproductive at different times. This approach ensures that the temporary coexistence of reproductive and non-reproductive females during this transition is not classified as a caste-structured phase.

For each colony, a state was considered present if it occupied at least 10% of the observation period after the initial transient. When only one state met this criterion, we classified the dynamics as non-cyclical. The two non-cyclical regimes shown in Fig. 3 correspond to all or some females being free to reproduce. When multiple states were present, we classified the dynamics as colony-wide cycles if both the states with all and no females free to reproduce were present, regardless of whether the intermediate state also met the cutoff; lower-bounded cycles if the states with all and some females free to reproduce were present, but not the state with none; and upper-bounded cycles if the states with some and no females free to reproduce were present, but not the state with all. Each parameter combination was assigned the most frequent regime across independent colonies. Extensive classification of these results can be found in the Supplementary Information Section S3.

## Data Availability

The study is theoretical; no new empirical data were generated. All simulated data are available at https://doi.org/10.5281/zenodo.23964531^102^.

## Code Availability

All scripts needed to replicate the results presented here are available at https://doi.org/10.5281/zenodo.23964531^102^.

## Acknowledgments

We thank members of the Tarnita and Kocher labs for helpful feedback. We also thank Daniel Kronauer and Miriam Richards for their thoughtful comments, which helped us improve the manuscript. We gratefully acknowledge support from the Simons Foundation (Award No. AWD1009224; C.E.T. and D.J), a Guggenheim Fellowship and a Collegium Helveticum senior Fellowship (C.E.T.), and the Packard Foundation (S.D.K.). S.D.K. is an HHMI Freeman Hrabowski Scholar.

