## Supplementary Information for "A simple set of behavioral rules can recapitulate Hymenoptera social diversity"

[1]Department of Ecology and Evolutionary Biology, Princeton University, Princeton, NJ 08544, USA
[2]Howard Hughes Medical Institute, Chevy Chase, MD, USA
[†]Equal contribution
[*]Corresponding author: djorge@princeton.edu, sarah.kocher@berkeley.edu, ctarnita@princeton.edu


#### Contents



| | | |
|---|---|---|
| **S1** | **Model description** | **2** |
| S1.1 | Egg laying and brood development | 2 |
| S1.2 | Reproductive-inhibition stimulus | 2 |
| S1.3 | Dispersal stimulus | 3 |
| S1.4 | Threshold responses and behavioral transitions | 3 |
| S1.5 | Adult emergence and recruitment | 3 |
| S1.6 | Homogeneous and heterogeneous colonies | 4 |
| **S2** | **Mathematical analysis of the model** | **5** |
| S2.1 | Group size reached | 5 |
| S2.2 | Number of reproductive females | 5 |
| S2.3 | General conditions for caste formation | 8 |
| **S3** | **Brood inhibition and colony dynamics; Figure 3** | **11** |
| **S4** | **Empirical counterparts for the theoretical model** | **13** |

### S1 Model description

We model the dynamics of a single nest containing adult females and developing brood as a continuous-time stochastic process. Adult females occupy one of two reversible behavioral states: reproductive, in which they lay eggs, or non-reproductive, in which they do not lay eggs and may engage in activities such as provisioning and foraging. Let $R(t)$ and $P(t)$ denote the numbers of reproductive and non-reproductive females, respectively, and let $N(t) = R(t) + P(t)$ be the adult group size. These behavioral states are not permanent: any female can gain or lose reproductive status. Each female has a reproductive inhibition threshold, $\theta_{RI,i}$, and a dispersal threshold, $\theta_{DP,i}$, which remain fixed throughout the dynamics. Females otherwise share the same behavioral and demographic parameters. We consider only females and do not include adult or brood mortality. In simulations of colony growth, new adults arise only through brood development; females that disperse are removed permanently from the focal nest.

#### S1.1 Egg laying and brood development

Each reproductive female lays eggs independently at a constant rate $b$. Eggs enter the first of $n_d$ successive developmental stages, progressing at rate $mn_d$; brood in the final stage emerge as adults at the same rate. Thus, each individual's total development time is the sum of $n_d$ independent exponential waiting times, with mean $m^{-1}$ and standard deviation $(m\sqrt{n_d})^{-1}$.

Increasing the number of stages reduces variation in development time without changing its mean. We express time in days and set $m = 1/30\,\text{day}^{-1}$ and $n_d = 150$ throughout. Total development therefore takes 30 days on average, with a standard deviation of approximately 2.45 days.

We distinguish total developing brood, $B(t) = \sum_{k=1}^{n_d} B_k(t)$, from the subset producing inhibitory signals, $L(t)$, which we interpret as larvae. Here, $B_k(t)$ denotes the number of brood in stage $k$. Developmental phase durations vary widely among Hymenoptera; we choose durations within this range by assigning stages 25–100 to the larval phase:

$$L(t) = \sum_{k=25}^{100} B_k(t). \tag{S1}$$

This gives expected egg, larval, and pupal durations of 4.8, 15.2, and 10 days, respectively. Larvae thus begin producing inhibition at a mean age of 4.8 days and cease upon pupation at a mean age of 20 days.

#### S1.2 Reproductive-inhibition stimulus

Reproduction is regulated by adult inhibition from reproductive nestmates and inhibition from larvae.

**Adult inhibition.** Each reproductive female exerts inhibition of total strength $\alpha$, distributed equally among her $N - 1$ nestmates. Non-reproductive females exert no inhibition, and females do not receive their own inhibition. Consequently, the inhibition experienced by a reproductive and a non-reproductive female is, respectively,

$$A^R = \alpha \frac{R-1}{N-1}, \qquad A^P = \alpha \frac{R}{N-1}, \qquad N > 1. \tag{S2}$$

We set adult inhibition to zero when a female is alone ($N = 1$).

**Brood inhibition.** Each larva contributes an inhibition stimulus of strength $\beta$, experienced equally by all adults. The total reproductive-inhibition stimuli are therefore

$$\sigma_{\text{RI}}^R = A^R + \beta L, \qquad \sigma_{\text{RI}}^P = A^P + \beta L. \tag{S3}$$

#### S1.3 Dispersal stimulus

A female's tendency to leave the nest depends on social and environmental cues. Each adult nestmate contributes $\delta$ to her dispersal stimulus, irrespective of behavioral state. When seasonal cues are included, declining foraging availability contributes an additional stimulus $\tau[1 - F(t)]$, where $\tau$ is the female's sensitivity to this decline. The dispersal stimulus experienced by a resident female is therefore

$$\sigma_{DP}(t) = \delta(N-1) + \tau[1 - F(t)]. \tag{S4}$$

Here, $F(t) = 1/\{1 + \exp[(t-S)/w]\}$ is foraging availability. Season length $S$ is measured from the onset of egg laying to the time at which foraging availability falls to one half, and $w$ sets how gradually it declines. We set $\tau = 0$ when seasonal cues are absent.

#### S1.4 Threshold responses and behavioral transitions

The response to a stimulus depends on its magnitude $\sigma$ relative to the focal female's threshold $\theta$. In the model, we use the sigmoid response

$$\Gamma_\eta(\sigma, \theta) = \frac{1}{1 + \exp[\eta(\theta - \sigma)]} \tag{S5}$$

when $\sigma > 0$, with steepness $\eta$ (For Fig. 2 and Extended Data Figs.1–3, we use the sigmoid response with $\eta = 30$; for Fig. 3 and the analytical results in S2, we use the sharp response in Eq. (S8)). When there is no stimulus ($\sigma = 0$), we set $\Gamma_\eta(\sigma, \theta) = 0$, to prevent inhibition or dispersal in the absence of the corresponding cue. At a positive stimulus equal to the threshold, the response is $1/2$; larger $\eta$ gives a sharper response.

A reproductive female $i$ becomes non-reproductive at rate $\lambda\Gamma(\sigma_{\mathrm{RI}}^{R}, \theta_{\mathrm{RI},i})$, whereas a non-reproductive female becomes reproductive at rate $\lambda[1 - \Gamma(\sigma_{\mathrm{RI}}^{P}, \theta_{\mathrm{RI},i})]$. A female disperses at rate $\lambda\Gamma(\sigma_{DP}, \theta_{DP,i})$, regardless of behavior state.

#### S1.5 Adult emergence and recruitment

When a new adult emerges, the emerging female either disperses immediately or joins the nest in one of the two behavioral states. If the nest contains $N$ adults before her emergence, the stimuli experienced by the emerging female are

$$A^E = \alpha R/N, \qquad \sigma_{\mathrm{RI}}^{E} = A^E + \beta L, \qquad \sigma_{DP}^{E} = \delta N + \tau[1 - F(t)]. \tag{S6}$$

The superscript $E$ denotes an emerging female. These entry responses determine her initial behavior before any inhibition she may subsequently exert as a reproductive resident. Writing $g_{\mathrm{RI}}^{E} = \Gamma(\sigma_{\mathrm{RI}}^{E}, \theta_{\mathrm{RI},i})$ and $g_{\mathrm{DP}}^{E} = \Gamma(\sigma_{DP}^{E}, \theta_{DP,i})$, her three possible outcomes have probabilities

$$\begin{aligned}
\Pr(\text{disperse}) &= g_{\mathrm{DP}}^{E}, \\
\Pr(\text{join as non-reproductive}) &= (1 - g_{\mathrm{DP}}^{E}) g_{\mathrm{RI}}^{E}, \\
\Pr(\text{join as reproductive}) &= (1 - g_{\mathrm{DP}}^{E})(1 - g_{\mathrm{RI}}^{E}).
\end{aligned} \tag{S7}$$

These probabilities sum to one. Once recruited, a female follows the same switching and dispersal rules as other residents.

##### S1.6 Homogeneous and heterogeneous colonies

In the homogeneous model, all females share thresholds $\theta_{\mathrm{RI}}$ and $\theta_{\mathrm{DP}}$. We set $\theta_{\mathrm{RI}} = 1$. In the heterogeneous model, one resistant female has an inhibition threshold $\Theta_{\mathrm{RI}} \geq \theta_{\mathrm{RI}}$, while the remaining females retain $\theta_{\mathrm{RI}} = 1$. This difference does not affect egg-laying rate or adult inhibition strength. Closed-colony simulations begin with $N$ adults: resident adults never disperse, and newly emerged females leave immediately. The numbers of resistant and non-resistant adults therefore remain fixed throughout these simulations.

### S2 Mathematical analysis of the model

Here, we analyze the model under some simplifying assumptions. First, we consider a sharp threshold response:

$$\Gamma(\sigma, \theta) = \begin{cases} 0, & \sigma < \theta, \\ 1, & \sigma \geq \theta. \end{cases} \tag{S8}$$

This corresponds to taking $\eta \to \infty$, with the additional convention that equality ($\sigma = \theta$) triggers inhibition or dispersal. Thus, a reproductive female switches to the non-reproductive state when $\sigma_{\mathrm{RI}}^{R} \geq \theta_{\mathrm{RI},i}$, whereas a non-reproductive female switches to reproduction only when $\sigma_{\mathrm{RI}}^{P} < \theta_{\mathrm{RI},i}$. Likewise, a female disperses when $\sigma_{DP}^{\geq} \theta_{DP,i}$. These transitions occur one female at a time, at rate $\lambda > 0$ per female.

We assume that adult behavioral dynamics occur much faster than brood development. Thus, the larval signal $\beta L$ is held constant, and brood development times and egg-laying rates do not enter this analysis. Colony growth is considered by assuming that females are introduced one at a time and that adult behavior reaches equilibrium before each new female is introduced. Unless stated otherwise, females are identical. We call a composition stable when no resident changes state under these fixed conditions. At a stable composition, reproductives must remain below their inhibition thresholds, non-reproductives must be at or above theirs, and, when dispersal is allowed, all females must experience dispersal stimuli below the dispersal threshold.

#### S2.1 Group size reached

We first consider growth from a solitary reproductive founder, with identical females, no brood inhibition ($\beta = 0$). We ask how large a group can become and persist.

When seasonal cues do not affect dispersal ($\tau = 0$), all resident females experience the same dispersal stimulus $\sigma_{DP} = \delta \cdot (N - 1)$. From equation (S4), residents therefore remain if $\delta \cdot (N - 1) < \theta_{DP}$. A newly emerging female perceives the dispersal stimulus from all resident females and therefore disperses if $\delta \cdot N \geq \theta_{DP}$. The colony therefore grows to size $N^*$, at which no resident disperses but all newly emerged females do, satisfying

$$\delta \cdot (N^* - 1) < \theta_{DP} \leq \delta N^*. \tag{S9}$$

**Result S2.1: Group size reached when seasonal cues do not affect dispersal**

Starting from a solitary female, a colony grows until reaching size

$$N^* = \left\lceil \frac{\theta_{DP}}{\delta} \right\rceil, \tag{S10}$$

assuming $\tau = 0$. Consequently, the colony is solitary when $\theta_{DP} \leq \delta$, and increasing tolerance ($\theta_{DP}/\delta$) permits increasingly large groups.

#### S2.2 Number of reproductive females

In this section, we omit dispersal and focus on the number of reproductives in colonies of fixed size $N \geq 2$.

##### S2.2.1 Adult-mediated inhibition

First, assume that the only source of reproductive inhibition is from adults ($\alpha > 0$ and $\beta = 0$). For a mixed group to remain at $R$ reproductives, those reproductives must avoid inhibition while their non-reproductive nestmates remain inhibited:

$$\alpha \frac{R-1}{N-1} < \theta_{RI} \leq \alpha \frac{R}{N-1}. \tag{S11}$$

For $\alpha > 0$, these inequalities give

$$R - 1 < \frac{\theta_{RI} \cdot (N-1)}{\alpha} \leq R. \tag{S12}$$

There is exactly one integer satisfying this condition, unless it exceeds the available number of females $N$, in which case all females reproduce.

**Result S2.2: Number of reproductives under adult inhibition**

For identical females at fixed group size $N \geq 2$,

$$\boxed{R^* = \min\left\{N, \left\lceil \frac{\theta_{RI} \cdot (N-1)}{\alpha} \right\rceil\right\}} \qquad (\alpha > 0). \tag{S13}$$

All females reproduce if $\alpha < \theta_{RI}$. A mixed group occurs if $\alpha \geq \theta_{RI}$, and a single female monopolizes reproduction if $\alpha \geq \theta_{RI} \cdot (N-1)$.

Below $R^*$, uninhibited non-reproductives enter reproduction; above $R^*$, inhibited reproductives leave it. Thus, every initial composition reaches the same reproductive number. Which females reproduce depends on the order of transitions, but their identities become fixed once the stable composition is reached. With the sharp response, the expected final reproductive number is therefore exactly $R^*$. Fluctuations in the number of reproductives are possible with a smooth sigmoid response, as seen in the unstable reproductive hierarchies in Fig. **2h.ii** and Extended Data Fig. **3**.

Now, suppose one female has threshold $\Theta_{RI} \geq \theta_{RI}$, while the remaining $N - 1$ females retain threshold $\theta_{RI}$. The final number of reproductives is still given by Result S2.2. In a caste-structured group where the resistant female reproduces, the ordinary females’ conditions for remaining in their respective states give the same interval as in inequality (S11). If the resistant female is non-reproductive, inhibiting her also inhibits every ordinary non-reproductive, while ordinary reproductives must remain below their threshold. These conditions again give the same interval. Resistance therefore does not change the number of reproductives; it instead changes which females can occupy the reproductive state.

**Result S2.3: Condition for a resistant female to be non-reproductive**

If $R^* < N$, the resistant female can remain *non-reproductive* only if

$$\Theta_{RI} \leq \alpha \frac{R^*}{N-1}. \tag{S14}$$

If this condition fails, she must be reproductive: she is not inhibited when non-reproductive and remains below her threshold after entering reproduction. If the condition holds, she may be either reproductive or non-reproductive, depending on the initial states and transition order. When $R^* = N$, all females, including the resistant female, reproduce.

##### S2.2.2 Brood-mediated inhibition

We next set $\alpha = 0$ and hold the larval signal $\beta L$ fixed. For identical females, all individuals perceive the same signal and have the same threshold. Thus, if one female is inhibited, all are.

**Result S2.4: Brood inhibition alone cannot produce caste structure**

In the absence of adult inhibition and inhibition threshold heterogeneity, the number of reproductives in a colony of $N$ females is

$$R^* = \begin{cases} N, & \beta L < \theta_{RI}, \\ 0, & \beta L \geq \theta_{RI}. \end{cases} \tag{S15}$$

Thus, brood inhibition alone cannot maintain a mixed reproductive composition (caste structure) among identical females.

We then consider the case in which females have distinct inhibition thresholds. Assume that one resistant female has a threshold $\Theta_{RI} \geq \theta_{RI}$. Then, even when inhibition levels are sufficient to make the ordinary females non-reproductive, the resistant female may remain reproductive.

**Result S2.5: Brood inhibition together with inhibition threshold heterogeneity produces caste structure at intermediate levels of inhibition**

In the absence of adult inhibition and with one resistant female, the number of reproductives in a colony of $N$ females is

$$R^* = \begin{cases} N, & \beta L < \theta_{RI}, \\ 1, & \theta_{RI} \leq \beta L < \Theta_{RI}, \\ 0, & \beta L \geq \Theta_{RI}. \end{cases} \tag{S16}$$

In the intermediate interval, only the resistant female reproduces. Unlike adult inhibition acting on identical females, this mechanism determines reproductive identity directly. The interval disappears when $\Theta_{RI} = \theta_{RI}$.

These are outcomes at a fixed larval signal $\beta L$. In the full model, an inhibited colony stops producing eggs and its existing larvae eventually pupate; inhibition can then fall and reproduction resume (Fig. **3**). For details on the distinct dynamics that emerge when brood dynamics are considered, see Section S3.

##### S2.2.3 Adult and brood inhibition together

With both sources of inhibition, a mixed group is stable when

$$\beta L + \alpha \frac{R-1}{N-1} < \theta_{RI} \leq \beta L + \alpha \frac{R}{N-1}. \tag{S17}$$

Thus, brood inhibition reduces the additional adult inhibition needed to supress a female from $\theta_{RI}$ to $\theta_{RI} - \beta L$.

**Result S2.6: Number of reproductives with both sources of inhibition**

For $N \geq 2$ and $\alpha > 0$, the final number of reproductives among identical females is

$$R^* = \min\left\{N, \max\left\{0, \left\lceil \frac{(\theta_{RI} - \beta L)(N-1)}{\alpha} \right\rceil\right\}\right\}. \tag{S18}$$

The outer minimum and maximum restrict the reproductive number to between zero and $N$. These limits correspond to no females reproducing and all females reproducing, respectively. All females reproduce when $\beta L + \alpha < \theta_{RI}$, no females reproduce when $\beta L \geq \theta_{RI}$, and some females reproduce (caste structure) when $\beta L < \theta_{RI} \leq \beta L + \alpha$.

For each mixed count $R \in \{1, \ldots, N-1\}$, the corresponding interval of larval inhibition is

$$\theta_{RI} - \frac{\alpha R}{N-1} \leq \beta L < \theta_{RI} - \frac{\alpha(R-1)}{N-1}, \qquad \beta L \geq 0. \tag{S19}$$

Increasing $\beta L$ therefore reduces reproduction in integer steps, provided that $\alpha > 0$. This gives the following result.

**Result S2.7: Brood can facilitate the establishment of caste structure when adult inhibition alone is too weak**

From Result S2.2, caste structure requires $\alpha \geq \theta_{RI}$. Then, Result S2.6 extends this condition to $\alpha \geq \theta_{RI} - \beta L$, provided that $\theta_{RI} > \beta L$. Brood inhibition thus facilitates the establishment of caste structure when adult inhibition alone is too weak. At $\beta L = \theta_{RI}$, even the last reproductive becomes inhibited, leaving the colony entirely non-reproductive.

In what follows, we again consider one resistant female, with inhibition threshold $\Theta_{RI} \geq \theta_{RI}$. So long as $\beta L < \theta_{RI}$, the number of reproductives in the colony remains as given in Result S2.6. As in Result S2.3, the resistant female is guaranteed to be one of the reproductives when

$$\Theta_{RI} > \beta L + \alpha \frac{R^*_{\text{hom}}}{N-1}, \tag{S20}$$

where $R^*_{\text{hom}}$ is the number of reproductives in the homogeneous case (Result S2.6). Once $\beta L \geq \theta_{RI}$, ordinary females cannot reproduce even in the absence of adult inhibition. The resistant female is then the only possible reproductive, and she remains reproductive until $\beta L$ reaches her own threshold. Thus,

$$R^*_{\text{het}} = \begin{cases} R^*_{\text{hom}}, & \beta L < \theta_{RI}, \\ 1, & \theta_{RI} \leq \beta L < \Theta_{RI}, \\ 0, & \beta L \geq \Theta_{RI}. \end{cases} \tag{S21}$$

For $\alpha = 0$, equations (S15) and (S16) apply directly.

#### S2.3 General conditions for caste formation

The main text distinguishes two mechanisms that can produce reproductive differentiation: state-dependent inhibition and pre-existing individual variation (Fig. **4a,b**). Here, we consider a fixed group of $N \geq 2$ females, omit dispersal, and determine the conditions under which reproductive and non-reproductive females can coexist.

##### S2.3.1 State-dependent inhibition

First, consider females that are identical before occupying different behavioral states. If all females have the same inhibition threshold $\theta_{RI}$, reproductive and non-reproductive females can coexist only if their states place them on opposite sides of this threshold.

**Result S2.8: Condition for caste structure through state-dependent exposure to inhibition**

For identical females with a shared inhibition threshold, a mixed group persists when

$$\boxed{\sigma_{RI}^{R} < \theta_{RI} \leq \sigma_{RI}^{P}.} \tag{S22}$$

Reproductives must therefore experience less inhibition than non-reproductives, with the shared threshold lying between the two signals. A difference in exposure alone is insufficient if both states remain on the same side of the threshold.

The inhibition-threshold may also depend on behavioral state. Suppose both states perceive the same inhibition signal $\sigma_{RI}$, but reproductives have threshold $\theta_{RI}^{R}$ and non-reproductives have threshold $\theta_{RI}^{P}$. A mixed group then persists when

$$\theta_{RI}^{P} \leq \sigma_{RI} < \theta_{RI}^{R}. \tag{S23}$$

Here, higher resistance is acquired with the reproductive state rather than being a fixed difference between females. Reduced exposure and increased resistance can also act together, provided that $\sigma_{RI}^{R} < \theta_{RI}^{R}$ and $\sigma_{RI}^{P} \geq \theta_{RI}^{P}$.

In the main text model, state dependence arises through adult inhibition, because females do not receive their own inhibition. A reproductive receives $\alpha/(N-1)$ less inhibition than a non-reproductive nestmate, placing the two states on opposite sides of the threshold at the stable number of reproductives. Reduced exposure to brood inhibition can provide the same advantage: a reproductive can remain below threshold while a brood-exposed non-reproductive remains inhibited (though this is not included in our model). Thus, either adult or brood inhibition can support caste structure through state-dependent effects.

##### S2.3.2 Pre-existing individual variation

Now, suppose all females perceive the same inhibition signal $\sigma_{RI}$, independently of their behavioral state, but differ in fixed thresholds $\theta_{RI,i}$. At equilibrium, female $i$ is reproductive if $\sigma_{RI} < \theta_{RI,i}$ and non-reproductive if $\sigma_{RI} \geq \theta_{RI,i}$. The final reproductive number $R^*$ is therefore the number of females whose thresholds exceed the shared signal.

**Result S2.9: Condition for caste structure through pre-existing threshold variation**

When all females perceive the same inhibition signal, a caste structure persists precisely when

$$\boxed{\min_{i} \theta_{RI,i} \leq \sigma_{RI} < \max_{i} \theta_{RI,i}.} \tag{S24}$$

The signal must reach the lowest threshold but remain below the highest, inhibiting at least one female while allowing at least one other to reproduce. Pre-existing variation therefore permits caste structure even when inhibition is independent of behavioral state.

Brood inhibition acting on one resistant female is the special case $\theta_{RI} \leq \beta L < \Theta_{RI}$. The same reasoning applies to adult inhibition if all adults exert equal inhibition regardless of their state (though this is not included in our model). Each female then receives inhibition of strength $\alpha$, and threshold variation produces caste structure when $\theta_{RI} \leq \alpha < \Theta_{RI}$. Thus, either source of inhibition can also support caste structure through pre-existing variation, as illustrated in Fig. **4a**.

State-dependent inhibition and pre-existing variation can operate together. For a mixed composition with $0 < R < N$ to persist, every female must satisfy the condition for remaining in her current state:

$$
\begin{aligned}
\sigma^{R}_{RI,i} &< \theta^{R}_{RI,i}, \quad \text{for every reproductive female } i, \\
\sigma^{P}_{RI,i} &\geq \theta^{P}_{RI,i}, \quad \text{for every non-reproductive female } i.
\end{aligned}
\tag{S25}
$$

All signals must be evaluated in the same colony composition.

### S3 Brood inhibition and colony dynamics; Figure 3

To characterize the reproductive dynamics generated by brood inhibition (Fig. 3), we classify each observation according to whether none, some, or all females are free to reproduce, meaning that they experience inhibition below their reproductive-inhibition thresholds. A state is classified as present if it occupies at least 10% of the observation period after the initial transient. We distinguish reproduction without cycles, where only one state is present, from cycles involving multiple states. Figure S1 illustrates how adult inhibition and differences in inhibition thresholds determine reproductive organization at a given larval inhibition signal $\beta L$. During the simulations, larval abundance changes over time, moving colonies vertically through these diagrams while adult inhibition and individual thresholds remain fixed. The colored arrows illustrate how these changes can connect regions in which all, some, or no females reproduce, generating the three types of cycles described below.

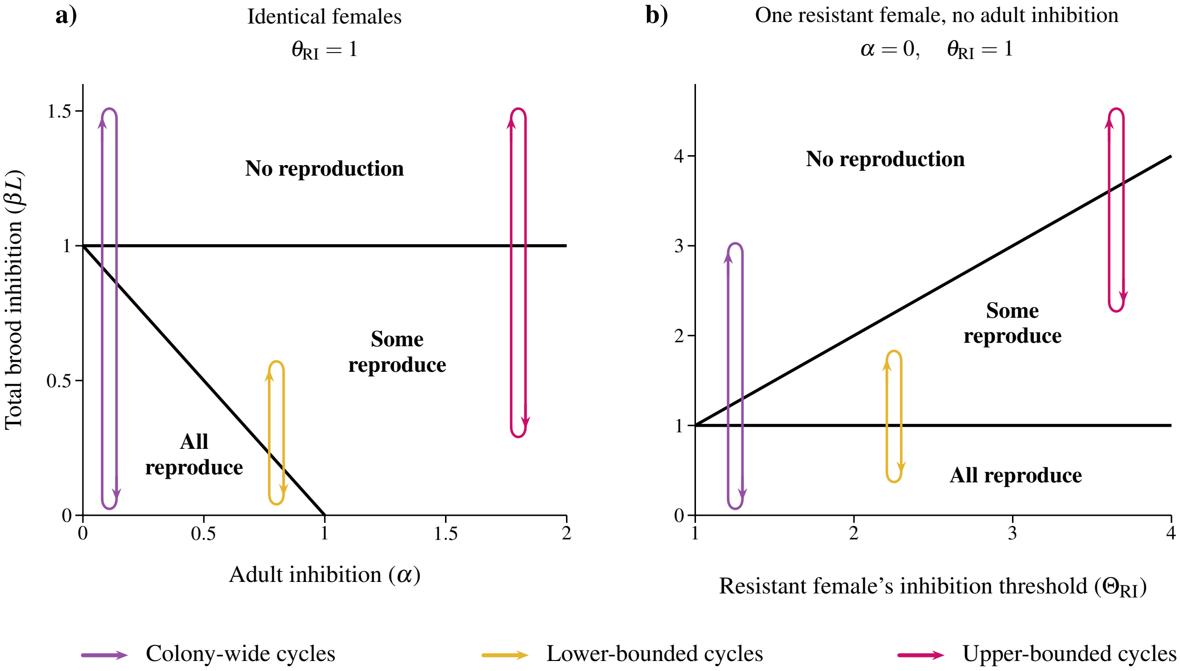



Supplementary Figure 1: **Brood inhibition and reproductive organization.** Black lines separate regions in which all, some, or no females are free to reproduce at equilibrium for a fixed larval inhibition signal $\beta L$. (**a**) Identical females with $\theta_{RI} = 1$, under varying adult inhibition strength $\alpha$. (**b**) One resistant female with threshold $\Theta_{RI} \geq \theta_{RI} = 1$, in the absence of adult inhibition ($\alpha = 0$). All other females retain $\theta_{RI} = 1$. Changes in larval abundance move colonies vertically through these diagrams. Colored arrows illustrate colony-wide cycles (purple), which connect the all reproduce and no reproduction regions; lower-bounded cycles (yellow), which connect the all reproduce and some reproduce regions; and upper-bounded cycles (magenta), which connect the some reproduce and no reproduction regions.

**Reproduction without cycles by all females.** This regime occurs when both adult-mediated and brood-mediated inhibition are weak. In a fully reproductive group, each female receives inhibition $\alpha + \beta L$, so all females remain below their thresholds when $\alpha + \beta L < \theta_{RI}$ (see the “all reproduce” region in Fig. S1a). Sustained reproduction by all females therefore requires $\alpha < \theta_{RI}$ and sufficiently weak brood inhibition that larval accumulation rarely brings the total stimulus to or above this threshold. Increasing $\alpha$ reduces the additional inhibition needed from larvae, restricting this regime to progressively lower values of $\beta$. Giving one female a higher threshold $\Theta_{RI}$ does not remove this restriction because the remaining females still have threshold $\theta_{RI}$.

**Reproduction without cycles by some females.** This regime occurs when inhibition maintains reproductive differentiation without producing substantial periods of colony-wide reproductive arrest. At low

$\beta$, sufficiently strong adult-mediated inhibition can maintain caste structure on its own (see Result S2.2). Brood inhibition can also supplement adult-mediated inhibition, allowing caste structure to persist even when $\alpha < \theta_{RI}$ (note how the “all reproduce” region shrinks as $\beta L$ increases in Fig. S1a). In the absence of adult-mediated inhibition ($\alpha = 0$), persistent caste structure requires a threshold difference ($\Theta_{RI} - \theta_{RI}$) large enough for the fluctuating larval signal to remain between the two thresholds. Brood inhibition must be strong enough to keep females with the baseline threshold inhibited while leaving the resistant female free to reproduce ($\theta_{RI} \leq \beta L < \Theta_{RI}$; see the “some reproduce” region in Fig. S1b). The larvae produced by the resistant female must therefore maintain inhibition at or above the baseline threshold without repeatedly bringing it to her own threshold. Increasing $\Theta_{RI}$ can extend this regime to higher values of $\beta$. At sufficiently high $\beta$, however, larval accumulation also inhibits the remaining reproductives, and the dynamics become cyclical.

**Colony-wide cycles.** Colony-wide cycles occur when brood-mediated inhibition is sufficiently strong and adult-mediated inhibition is weak. These cycles connect the “all reproduce” and “no reproduction” regions (purple arrows in Fig. S1a,b). Larval accumulation must generate enough inhibition to suppress the entire colony, while adult-mediated inhibition must be weak enough to permit an all-reproductive phase when larval abundance declines ($\alpha < \theta_{RI}$). As larvae accumulate, reproduction is suppressed and egg production declines. As these larvae pupate, inhibition decreases, allowing reproduction to resume. The resulting cohort of larvae then re-establishes colony-wide reproductive arrest. Increasing $\Theta_{RI}$ generally shifts this regime toward higher values of $\beta$ because inhibition must also suppress the resistant female. In the strong-inhibition limit $\beta \geq \Theta_{RI}$, a single larva is sufficient to inhibit every female, whereas in the absence of larvae all females are free to reproduce provided $\alpha < \theta_{RI}$.

Colony-wide cycles can also include an intermediate caste-structured phase when $\alpha > 0$, $\Theta_{RI} > \theta_{RI}$, or both. At intermediate larval abundance, brood inhibition can supplement adult-mediated inhibition so that only some females are inhibited. If females differ in their thresholds, the brood stimulus can itself fall between the baseline and resistant thresholds. Either mechanism can produce a transient caste-structured phase between colony-wide reproduction and arrest, as illustrated by the purple arrows passing through the “some reproduce” region in Fig. S1a,b.

**Lower-bounded cycles.** Lower-bounded cycles occur at weak adult-mediated inhibition and intermediate brood-inhibition strengths, where larval accumulation periodically suppresses part of the colony without producing substantial periods of colony-wide reproductive arrest (yellow arrows in Fig. S1a,b). With identical females, this requires $0 < \alpha < \theta_{RI}$ so that adult-mediated inhibition differentiates females by reproductive state while still allowing all females to reproduce when larval abundance is low. As larvae accumulate, brood inhibition supplements adult-mediated inhibition and reduces the number of reproductives. As larvae pupate, inhibition declines and the colony returns to an all-reproductive phase. In the absence of adult-mediated inhibition, lower-bounded cycles require threshold heterogeneity. The brood stimulus $\beta L$ periodically crosses $\theta_{RI}$ while generally remaining below $\Theta_{RI}$. Females with the baseline threshold therefore alternate between reproductive and non-reproductive phases while the resistant female remains free to reproduce.

**Upper-bounded cycles.** Upper-bounded cycles occur when brood inhibition periodically suppresses all reproductives, but an all-reproductive phase is largely prevented (magenta arrows in Fig. S1). When adult-mediated inhibition is sufficiently strong ($\alpha \geq \theta_{RI}$), only part of the colony can sustain reproduction even when larval abundance is low. At sufficiently high $\beta$, the larvae produced by these females generate enough inhibition to induce colony-wide reproductive arrest. As the larvae pupate, adult-mediated inhibition re-establishes caste structure. Upper-bounded cycles can also occur when adult-mediated inhibition is weak or absent if females differ sufficiently in their thresholds. In this case, $\beta L$ remains at or above $\theta_{RI}$ for most of the cycle but rises to and falls below $\Theta_{RI}$, alternately inhibiting the resistant female and releasing her from inhibition.

### S4 Empirical counterparts for the theoretical model

Our model generates different forms of social organization by varying the regulation of dispersal and reproduction. Here, we describe the empirical examples used throughout the main text and clarify their correspondence with the model. We focus on observed social patterns and, where the mechanisms producing them are known, relate these mechanisms to those represented in our model. Where the mechanisms remain unresolved, we use the model to propose hypotheses for how the observed patterns could arise.

**Solitary nesting (Fig. 2d).** Low social tolerance can lead to solitary nests because newly emerged females and joiners disperse rather than remain with the resident female. This is consistent with the high occurrence of avoidance behaviour observed in solitary halictid bees in circle tube experiments, relative to communal and eusocial bees, which we interpret as low social tolerance[1]. However, a solitary nest may not strictly indicate low tolerance. Short seasons can limit opportunities for mothers and offspring to overlap in the same nest (Fig.2b,c). Importantly, this only holds if nests are founded by a single female and joining does not occur.

**Temporary casteless associations (Fig. 2e.i).** The model can generate transient associations of two reproductive females. Temporary nest sharing has been documented in four solitary bee species: *Andrena vaga*, *Anthophora plumipes*, *Colletes cunicularius*, and *Osmia rufa*[2]. Likewise, temporary nest sharing has been documented in the solitary wasp *Cerceris simplex*[3]. These associations arise through the entry of independently nesting females of the same generation into occupied nests. It has been proposed that these associations arise due to attempted nest usurpation, brood parasitism, or incidentally, when females enter occupied nests without distinguishing them from abandoned ones[2,3].

In *Cerceris simplex*, females use nests for brood rearing without continuously residing in them. Thus, co-nesting females rarely encounter one another, but encounters can provoke antagonistic behaviour and the eviction of one female[3]. In the model, infrequent encounters could be represented by a smaller effective contribution $\delta$ from each nestmate, allowing females to share a nest temporarily even when their dispersal threshold $\theta_{DP}$ is low.

**Temporary caste-structured associations (Fig. 2e.ii).** The model also generates temporary associations in which one female reproduces while another remains non-reproductive. In some *Anischnogaster* species, nests are usually occupied by a single female but occasionally contain a mother-daughter association[4,5]. When this happens, the daughter stays in the nest with her reproductive mother, acting as a foragers before dispersing away.

**Season length, social plasticity, and within-population variation (Fig. 2b,c,f).** In the model, a longer season gives daughters more time to emerge and remain in the natal nest before the foundress disperses. In some sweat bees, solitary nesting predominates at higher latitudes or elevations, where active seasons are shorter, whereas social nesting is more common in populations with longer seasons[6,7]. A transplant experiment in *Halictus rubicundus* shows this remarkable social plasticity: in Belfast, all nests observed over four years were solitary, yet when foundresses from this population were transplanted to Sussex, 46% of the 28 nests they founded became social[8]. This link between emergence timing and social nesting leads to the prediction that, at intermediate season lengths, differences in when daughters emerge can yield both solitary and social nests within the same population (Fig. 2f). Solitary and social nests have also been documented within populations of the sweat bee *Augochlorella striata*[9] and the small carpenter bee *Ceratina teunisseni*[10].

**Casteless groups (Fig. 2g.i).** When females tolerate nestmates and reproductive inhibition is sufficiently weak, the model generates long-lasting groups in which all females can reproduce. Several communal bee species provide an empirical comparison[11,12]. In some communal bees, groups form through early-season joining, but, if they last long enough, daughters may join the group later in the season[13,14]. Casteless groups also occur in wasps[15] and among ant foundresses[16]. In the latter, the casteless organization is restricted to the period prior to worker emergence, after which competition among the original foundresses often leaves only one surviving queen. Importantly, a casteless group does not imply identical reproductive contributions, as individual variation or simply chance may cause some females to lay more eggs than others.

**Casteless groups with transient castes (Fig. 2g.ii).** The model can generate groups of reproductive females where an individual can occasionally become non-reproductive and later resume reproduction. The wasp *Zethus miniatus* provides a useful comparison. Females share a nest and normally provision their own brood, yet “when old, or subordinated through repeated aggression, she may leave the nest, become idle, or temporarily engage in worker-like behaviors, such as nest patrolling and caring for an orphaned offspring”[17]. Apparently, females adopting orphaned brood have undeveloped or slowly developing ovaries, suggesting that this is a temporarily non-reproductive state[18]. These observations suggest the emergence of a transient “worker-like” non-reproductive caste in an otherwise casteless society.

**Caste-structured groups through adult-mediated inhibition (Fig. 2h).** In the model, reproductive inhibition can lead to groups with reproductive and non-reproductive females. Such reproductive division of labor is present in several species, including the emblematic eusocial ones[11,19,20]. We find that caste structure can emerge due to reproductive inhibition produced by reproductive females.

Adult-mediated reproductive inhibition can operate through several distinct mechanisms. Aggressive interactions and queen pheromones have been shown to contribute to the suppression of reproductive physiology in several species[21–26]. Reproductive inhibition can also occur after eggs are laid. In the orchid bee *Euglossa dilemma*, subordinate females provision brood cells and lay eggs, but dominant females eat and replace subordinate-laid eggs, producing nearly complete reproductive skew[27]. Thus, oophagy maintains reproductive asymmetry even though subordinate females continue to lay eggs.

A key simplifying assumption in our model is that only reproductive females produce adult-mediated inhibition. This is motivated by evidence that dominance behavior and chemical signaling can both be associated with reproductive status. In *Harpegnathos saltator*, workers transitioning to reproduction become aggressive and acquire chemical profiles characteristic of egg layers, whereas those losing dominance revert towards subordinate behavioural and chemical profiles[28]. In the facultatively eusocial bee *Megalopta genalis*, queen inhibitory pheromone levels predict her oviposition rates[29]. Fertility-associated chemical differences also occur in solitary bees such as *Centris analis*, supporting the possibility that chemical cues tied to reproductive status in solitary precursors were co-opted for inhibition[30]. Reproductive state can also affect sensitivity to inhibition: in honeybees, queen mandibular pheromone prevents worker ovarian activation but, on its own, does not restore suppression once ovaries have activated[31]. Together, these findings suggest that both the production and effectiveness of inhibitory stimuli can depend on reproductive state.

**Caste structure with unstable reproductive hierarchies (Fig. 2h.ii and Extended Data Fig.3).** The number and identity of reproductive females can fluctuate within a caste-structured colony. In the model, this occurs when inhibition is insufficient to keep all non-reproductive females permanently suppressed. Upon becoming reproductive, a female increases the inhibitory stimulus experienced by her nestmates, causing the number of reproductives to decline again. During this turnover, previously reproductive females may be replaced.

Reproductive replacement has been documented in bees, wasps, and queenless ants. In *Xylocopa* *pubescens*, a dominant reproductive can be replaced by a daughter or an intruding female, while the superseded female may remain as a worker[32]. In *Polistes annularis*, genetic analyses have inferred changes in reproductive dominance over colony development[33]. Similarly, in the queenless ant *Dinoponera quadriceps*, an ascending worker can replace the dominant reproductive[34]. However, reproductive turnovers in nature can also end in lethal aggression rather than a change in reproductive role.

**Reproductive cycles and brood inhibition (Fig. 3a–c).** In our model, brood-mediated inhibition can generate reproductive cycles in solitary and social species alike. Alternation between reproduction and reproductive arrest occurs in several taxa. In the solitary, progressively provisioning wasp *Synagris cornuta*, females alternate between periods of fast oocyte growth, associated with cell construction and oviposition, followed by periods of slow oocyte growth, associated with larval provisioning[35]. In the orchid bee *Euglossa viridissima*, a solitary foundress provisions a batch of brood cells and then guards the nest for an extended period before resuming reproduction[36]. In the clonal raider ant *Ooceraea biroi*, colonies are queenless and alternate between synchronized worker egg laying and a brood-care phase in which ovarian activity is suppressed[37]. In phasic army ants, colonies alternate between a reproductive phase in which only the queen lays eggs and a brood-care phase without egg laying[38].

Across these examples, non-reproductive phases are associated with brood presence (or presence of a particular stage of brood development), but this association alone does not establish that brood drives the cycles. A direct causal role has been demonstrated in the clonal raider ant: manipulating larval presence induces transitions between reproductive and brood-care phases, and a larval pheromone has been identified that suppresses adult egg laying[37,39]. Together with our model, these findings and the widespread inhibitory effect of brood on female reproduction[24,40,41] suggest that reproductive cycles in other solitary and social species may also be driven by brood inhibition.

**Caste-structured groups and brood inhibition (Fig. 3d).** Brood inhibition can facilitate caste formation through either of the pathways identified in the model. When females have identical thresholds, brood inhibition can supplement adult-mediated inhibition, allowing caste structure to emerge even when adult-mediated inhibition alone is too weak (Fig. 3d.i). Experimental evidence in eusocial species indicates that brood contributes to the regulation of worker reproduction alongside queen-mediated inhibition. In honeybees, both queen mandibular pheromone and a pheromone produced by young larvae suppress worker ovarian activation[24]. In *Bombus impatiens*, experiments show that queen-derived chemical cues reduce worker ovarian activation, with stronger suppression when brood is also present[40]. These studies suggest that brood may contribute to maintaining a high reproductive skew in eusocial colonies, consistent with our theoretical findings.

When females differ in their sensitivity to inhibition, brood inhibition can produce reproductive differentiation even without adult inhibition. Evidence from the clonal raider ant *Ooceraea biroi* suggests that developmental nutrition can contribute to such differences. Increased larval nutrition can promote the development of intercastes, individuals that have more ovarioles and are more resistant to larval inhibition than regular workers. These individuals maintain greater ovarian activity during the brood-care phase[42] and might start reproducing earlier in the reproductive phase. Together with our model, these findings suggest that caste structure could arise from brood inhibition and inhibition-threshold heterogeneity alone.
